# Reprogramming of non-CAR T cells predicts and drives CD19-CAR T cell therapy-associated toxicities in B-cell lymphoma patients

**DOI:** 10.64898/2026.12.23.776336

**Authors:** Simone Ambrosini, Tobias Wertheimer, Mariana Moore, Julien Chabbey, Weeda Mamozai, Sebastian M Stolz, Minqi Lin, Manuel Kauffmann, Maximilian M. Schaefer, Can Ulutekin, Florian Ingelfinger, Stefanie Reisenauer, Hosna Baniadam, Marta Pinto Carbo, Odit Gutwein, Marijana Saric, Carla Merten, Chiara Alberti, Aakriti Sethi, Susanne Unger, Nathan Wolfensberger, Vasiliki Papadopoulou, Philipp Hockl, Markus G Manz, Antonia MS Müller, Corinne C Widmer, Wolfgang Huber, Thorsten Zenz, Burkhard Becher, Stefanie Kreutmair

**Affiliations:** Institute of Experimental Immunology, University of Zurich, Zurich, Switzerland; University Medical Center Freiburg, Freiburg i. Br., Germany; Department of Medical Oncology and Hematology, University Hospital and University of Zurich, Switzerland; Current Address: Marc and Jennifer Lipschultz Precision Immunology Institute, Department of Immunology and Immunotherapy, Icahn School of Medicine at Mount Sinai, New York, NY, USA; Department of Biology, ETH Zurich, Zurich, Switzerland; German Cancer Consortium (DKTK) Partner site Freiburg, a partnership between DKFZ and Medical Center– University of Freiburg, Heidelberg, Germany; European Molecular Biology Laboratory, Heidelberg, Germany; Gray Faculty of Medicine, Tel Aviv University, Tel Aviv, Israel; Comprehensive Cancer Center Zurich, Switzerland; Department of Blood Group Serology and Transfusion Medicine, Medical University of Vienna, Vienna, Austria; Department of Hematology, University Hospital Basel, Basel, Switzerland; The LOOP Zurich, University of Zurich, Switzerland

## Abstract

Immune-mediated toxicities of chimeric antigen receptor (CAR) T cell therapy, including cytokine release syndrome (CRS), immune effector cell-associated neurotoxicity syndrome (ICANS) and hematotoxicity (ICAHT), contribute to non-relapse mortality. The role of the patient’s immune contexture, comprising CAR^pos^ and CAR^neg^ immune cells, remains poorly understood in this regard.

Here we show that CAR^neg^ T cells are not passive bystanders but dynamically reprogrammed, toxicity-specific contributors to immunopathology, based on longitudinal single-cell proteomic profiling of the immune ecosystem across two patient cohorts. Severe ICANS is partly encoded pre-infusion: a Th1-skewed cytotoxic CD4⁺ effector state present at apheresis preceded severe ICANS and reappeared in manufactured CAR⁺ T cells. CAR^neg^ T cells emerged as key cytokine sources (TNF, GM-CSF), shaping an inflammatory host-environment with subsequent ICANS. Early ICAHT reflects a cytotoxic, marrow-tropic bystander T cell switch upon CAR T cell therapy, whose persistence, coinciding with CD47 "don’t-eat-me" retention favoring late ICAHT persistence.

These findings challenge the CAR^pos^ T cell-centric model and position CAR^neg^ T cells as predictive correlates and immunopathologic effector in CAR T cell therapy-associated toxicity.

## Introduction

CD19-directed chimeric antigen receptor (CAR) T cell therapy has transformed the treatment of patients with relapsed or refractory (R/R) B cell malignancies. Pivotal trials in the second line and beyond setting have demonstrated overall response rates of 40-83% in R/R large B cell lymphoma (LBCL), with approximately 40-50% of patients achieving durable long-term remissions^1–3^. These results represent a dramatic improvement over prior salvage chemotherapy, which was associated with a median overall survival of approximately six months after relapse in DLBCL^4^.

Despite this positive clinical impact, CAR T cell therapy is frequently complicated by potentially life-threatening immune-mediated toxicities. Cytokine release syndrome (CRS) occurs in 42-90% of patients, immune effector cell-associated neurotoxicity syndrome (ICANS) in 31-51% and immune effector cell-associated hematotoxicity (ICAHT) in up to 83%, with severe grades representing a clinically relevant burden^5^. Non-relapse mortality (NRM) accounts for approximately 7.4% of patient deaths after CAR T cell therapy; CRS and ICANS together account for approximately 1 in 10 NRM events, whilst infections, which strongly correlate with ICAHT severity, account for roughly half of NRM^6,7^. Standardized grading of CRS and ICANS is performed according to ASTCT consensus criteria^8^, whilst EHA/EBMT grading criteria have been established for ICAHT^7,9^. CRS arises from a systemic release of pro-inflammatory cytokines including IL-6, IFN-γ, TNF, and GM-CSF, driven by activated CAR^pos^ T cells and amplified by myeloid cell engagement, particularly macrophages producing IL-1 and IL-6^10,11^. ICANS follows the systemic inflammatory cascade, with blood-brain barrier (BBB) disruption facilitating immune cell and cytokine infiltration into the central nervous system^12^. ICAHT is the least mechanistically understood toxicity and manifests as prolonged cytopenia that substantially increase the risk of severe infections. Overall, severe toxicity results in a substantial burden on healthcare systems, requiring extensive clinical and financial resources^13^.

Current mechanistic understanding focuses primarily on CAR^pos^ T cells and myeloid cells as drivers of toxicity, but the contribution of non-transduced (CAR^neg^) T cells remains poorly understood^14–16^. Unlike CAR^pos^ T cells, CAR^neg^ T cells are already present pre-infusion and numerically dominate the post-infusion immune compartment, yet their specific roles in driving or amplifying individual toxicities have not been systematically investigated. Furthermore, validated pre-infusion immune biomarkers that predict individual toxicity risk are largely lacking, hampering the development of preventive clinical strategies^5,14^.

Here, we applied a systems immunology approach to longitudinally profile both CAR^pos^ and CAR^neg^ immune compartments in patients with R/R B cell lymphoma treated with anti-CD19 CAR T cell therapy. We analyzed two independent cohorts covering relapses to day 49 post-infusion. By integrating immune features with detailed individual clinical toxicity data using advanced statistical modelling, we dissect the immune programs underlying CRS, ICANS, and both early and late ICAHT.

## Results

### Patient cohort and longitudinal immune profiling

To dissect the broad immune ecosystem throughout CAR T cell therapy and identify immune signatur.es associated with therapy-related adverse events, we longitudinally studied 168 peripheral blood mononuclear cell (PBMC) samples from 45 patients of two independent cohorts (cohort 1/2: n=33/12) with R/R B cell lymphoma treated with anti-CD19 CAR T cell therapy (Fig. 1a, Extended Data Fig. 1a, Supplementary Table 1). Cohort 1 covered 12 time points (relapse, holding, apheresis, bridging, lymphodepletion, day 0 (before CAR T cell infusion), 1, 7, 14, 21, 28, and 49 post-infusion) and cohort 2 one time point (day 0), next to single measurements from 14 healthy controls (cohort 1/2: n=8/6) (Fig. 1a,b, Extended Data Fig. 1a,c). The primary focus was the larger longitudinal data from cohort 1. Cohort 1 comprised 63.6% male (21/33), with a median age of 63 years (range 35-85) (Fig. 1c,d). Patients received either tisagenlecleucel (Tisa-cel) (45%; 15/33), axicabtagene ciloleucel (Axi-cel) (45%; 15/33) or brexucabtagen autoleucel (Brexu-cel) (9%; 3/33) (Fig. 1c, d). Diffuse large B cell lymphoma was the most prevalent disease (58%; 19/33), followed by follicular lymphoma (9%; 3/33), mantle cell lymphoma (9%; 3/33), high-grade B cell lymphoma (6%; 2/33), primary large B-cell lymphoma of immune-privileged sites (6%; 2/33), diffuse large B-cell lymphoma/ high grade B-cell lymphoma with MYC and BCL2 rearrangements (6%; 2/33), primary cutaneous diffuse large B-cell lymphoma leg type (3%; 1/33), and primary mediastinal B cell lymphoma (3%; 1/33) (Fig. 1c, d). Cohort 2 served as an independent validation cohort for results at day 0 (Extended Data Fig. 2a,b,c,d).

**Figure 1:**
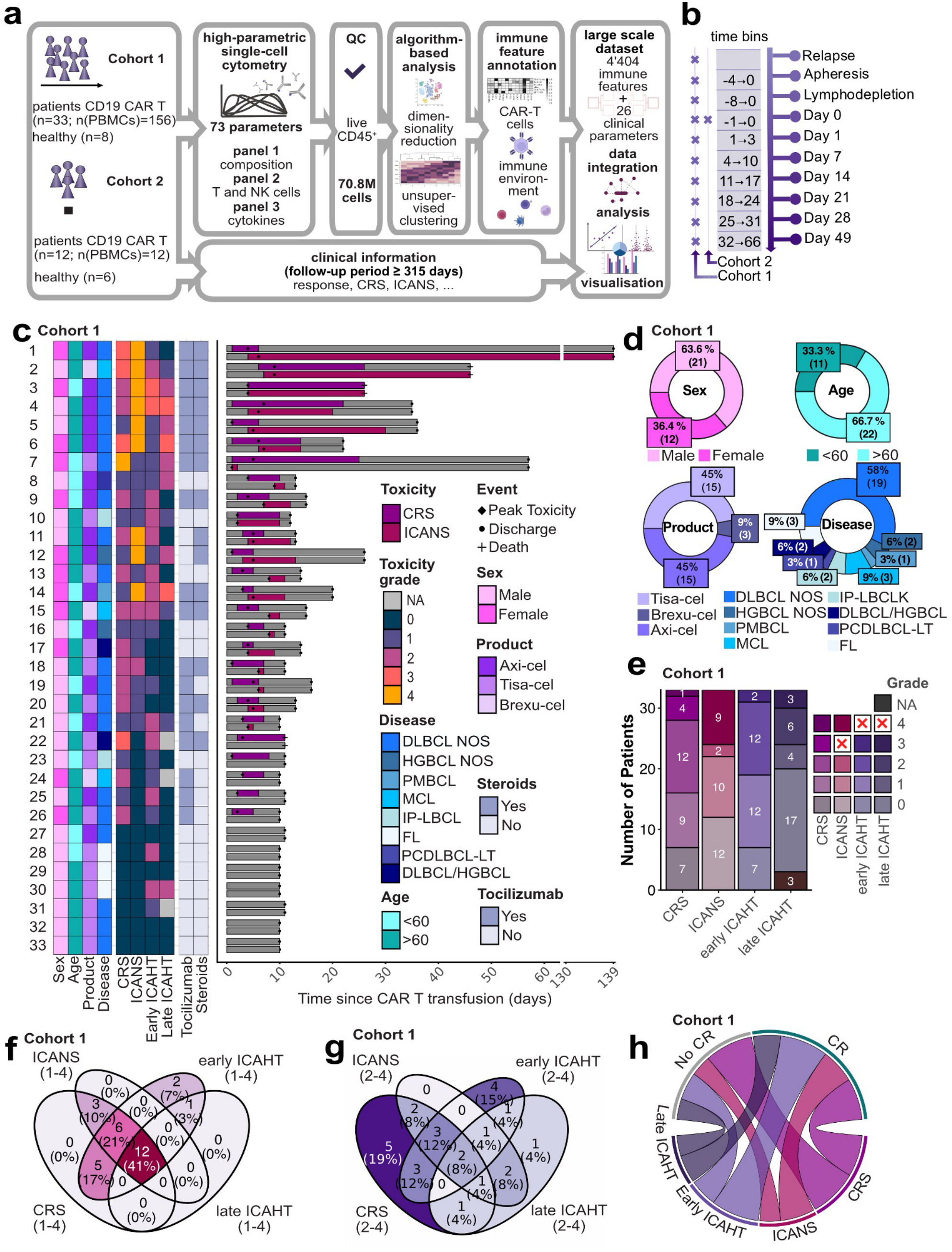
Study scheme and clinical cohort characteristics. **(a)** Scheme visualizing the study design of the analyzed patient cohorts and systems immunology approach. (**b)** Sampling scheme and time bins across the clinical course indicated for each cohort. (**c)** Heatmap displaying demographic and clinical characteristics of each cohort 1 patient. Swimmer plot for cohort 1 summarizing hospitalization duration, clinical outcome (death or discharge) and occurrence and duration of CRS and ICANS (**d)** Distribution of cohort 1 patients by sex, age group, CAR T cell product and diagnosis. (**e)** Patient distribution across CRS, ICANS, early ICAHT and late ICAHT grades. (**f,g)** Venn diagrams showing co-occurrence of any-grade toxicities **(f)** and severe toxicities (grade 2-4) **(g)** across CRS, ICANS, early ICAHT and late ICAHT. (**h)** Chord diagram showing the relationship between toxicity types (grades 2-4) and 3-month complete remission status. CRS and ICANS were graded according to ASTCT consensus criteria; ICAHT was graded according to EHA/EBMT criteria. DLBCL NOS, diffuse large B-cell lymphoma not otherwise specified; FL, follicular lymphoma; MCL, mantle cell lymphoma; HGBCL NOS, high-grade B-cell lymphoma not otherwise specified; IP-LBCL, primary large B-cell lymphoma of immune-privileged sites; DLBCL/HGBCL, diffuse large B-cell lymphoma/high-grade B-cell lymphoma with MYC and BCL2 rearrangements; PCDLBCL-LT, primary cutaneous diffuse large B-cell lymphoma, leg type; PMBCL, primary mediastinal B-cell lymphoma.

Four toxicity types were investigated: CRS, ICANS, early ICAHT (neutropenia ≤30 days post-infusion) and late ICAHT (neutropenia >30 days), each graded from 0 to 4 per established consensus criteria (Figure. 1c, e; Supplementary Table 1, Early ICAHT (EHA/EBMT grade), Late ICAHT(EHA/EBMT grade))^6,8^. In cohort 1, CRS occurred in 26 of 33 patients (79%), with a median onset of 2 days post-infusion, and severe cases (grade 2-4; 17/26 patients) peaking between 1 and 9 days post-infusion (Fig. 1c, Extended Data Fig. 1b). ICANS developed in 21 of 33 patients (64%), with median onset on day 4, and severe cases (grade 2-4; 11/21 patients) peaking between day 4 and 9 after onset (Fig. 1c, Extended Data Fig. 1b). Patients with higher grade and prolonged toxicity had significantly prolonged hospital stays (Fig. 1c, Extended Data Fig. 1e). Three patients died before hospital discharge; all had severe early ICAHT; one died due to infection, one died with and one from severe neurotoxicity. Toxicity co-occurrence was extensive overall (Fig. 1f), though severe-grade toxicities showed less pronounced overlap (Fig. 1g); no significant association of grade 2-4 toxicity and 3-month remission status was detected (Fig. 1h).

### CAR^neg^ T cells mirror their CAR^pos^ counterparts and dominate the post-infusion cytokine response

To identify simultaneously the major immune compartments, we performed a systems immunology analysis of all CD45^+^ PBMCs. High-parameter spectral flow cytometry was based on three complementary panels with 73 parameters in total for detection of CD4^+^ T cells, CD8^+^ T cells, NK cells, myeloid/DC populations, and B cells, as well as their functional states and cytokine expression (Extended Data Fig. 1d). CAR T cell treated patients exhibited a reduction in the frequency of B cells in the peripheral blood compared to healthy donors (Extended Data Fig. 3a).

Within the global immune landscape, CAR^pos^ (Fig. 2a,b) and CAR^neg^ T cells (Fig. 2c) demonstrated eight and 11 phenotypically distinct subsets, including conventional and unconventional populations, with distinct expression profiles each (Extended Data Fig. 3b,c). Despite substantial inter-patient variability (Extended Data Fig. 3e), following infusion, total CAR^pos^ T cell frequencies increased, with CAR^pos^ CD8^+^ T cells predominating over CAR^pos^ CD4^+^ T cells up to day 28 (Fig. 2d, Extended Data Fig. 3d, f). Moreover, CAR^pos^ T cell subsets showed enhanced effector differentiation to CD8^+^ terminally differentiated effector memory (Temra) cells starting at day 14 post-infusion (Fig. 2d), closely mirroring the CAR^neg^ T cell composition dynamics (Fig. 2e).

**Figure 2:**
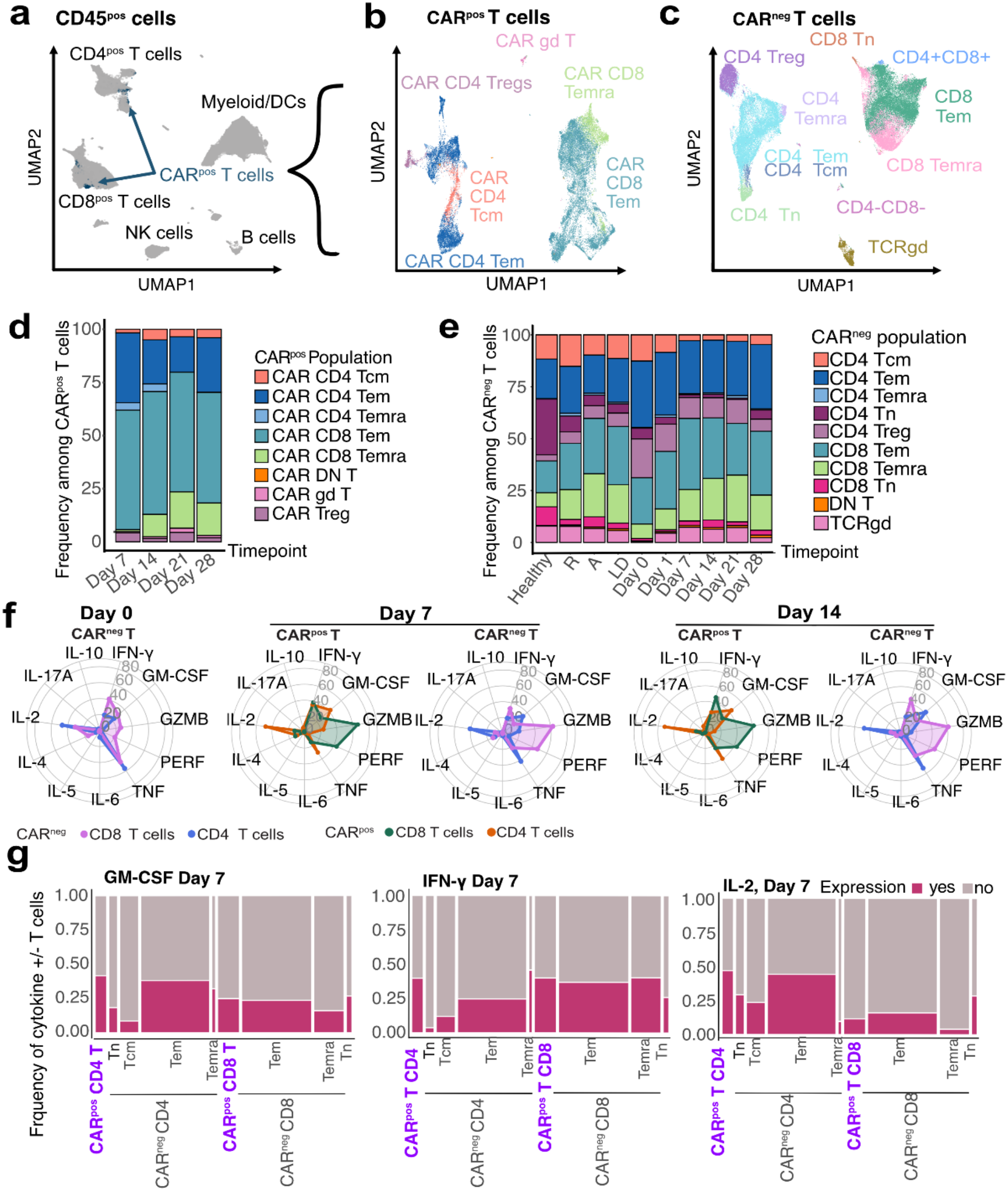
CAR^neg^ T cells mirror their CAR^pos^ counterparts and dominate the post-infusion cytokine response. **(a)** UMAP visualization of live CD45^+^ PBMCs showing major immune compartments, including CD4^+^ T cells, CD8^+^ T cells, NK cells, myeloid/dendritic cells, B cells and CAR^pos^ T cells. (**b)** UMAP of CAR^pos^ T cells annotated by FlowSOM-defined subsets, including CAR^pos^ CD4^+^ central memory (Tcm), effector memory (Tem) and regulatory T (Treg) cells, CAR^pos^ CD8^+^ Tem and Temra cells, γδ T cells and double-negative T cells. **(c)** UMAP of CAR^neg^ T cells annotated annotated by FlowSOM-defined subsets, including naive, central memory, effector memory and terminally differentiated effector memory CD4^+^ and CD8^+^ T cells, Treg cells, γδ T cells and double-negative T cells. **(d)** Stacked bar plots showing the relative composition of CAR^pos^ T cell subsets across post-infusion time points. **(e)** Stacked bar plots showing the relative composition of CAR^neg^ T cell subsets in healthy donors and across patient sampling time points before and after CAR T cell infusion. **(f)** Radar plots showing cytokine and effector-molecule expression profiles in CAR^pos^ and CAR^neg^ CD4^+^ and CD8^+^ T cells at indicated time points, following *ex vivo* restimulation with PMA and ionomycin. **(g)** Relative contribution of T cell subsets to GM-CSF, IFN-γ and IL-2 expression at day 7 after infusion. Bars show cytokine-positive and cytokine-negative fractions within the indicated T cell subsets.

Longitudinal cytokine profiling revealed that CAR^pos^ CD8^+^ T cells largely displayed a cytotoxic phenotype with expression of granzyme B (GZMB), perforin (PERF) and IFN-γ, whereas CAR^pos^ CD4^+^ T cells highly expressed key cytokines such as IL-2, GM-CSF and TNF (Fig. 2f). Again, CAR^neg^ T cells mirrored their CAR T cell counterparts, with increasing similarity post-CAR T cell infusion (Fig. 2f, Extended Data Fig. 4a-l). Analysis of the relative contributions of T cell subsets to cytokine expression revealed CAR^pos^ T cells as only a minor source of key cytokines as GM-CSF, IFN-γ and IL-2 (Fig. 2g).

These findings establish the longitudinal kinetics and functional inter- and intra-patient heterogeneity of the T cell compartment, providing the cellular context for toxicity-specific immune signatures.

### CAR^neg^ T cells are a major source of toxicity-associated immune alterations and show a proliferative program with toxicity-specific kinetics

Based on our systems immunology dataset including both CAR^pos^ and CAR^neg^ populations, in total 4 404 individual immune features were curated – cell (subset) frequencies and molecule expression values – and integrated with 39 clinical parameters (Supplementary Table 1; Fig. 1a). To identify immune features significantly altered between patients demonstrating mild (grade 0-1) versus severe (grade 2-4) toxicity, we performed linear modelling with empirical Bayes moderation leveraging the limma framework (Fig. 3a). Across all time points, we identified 1193 alterations at FDR of 5% with both shared and toxicity-specific patterns (Fig. 3b,c, Extended Data Fig. 5).

**Figure 3:**
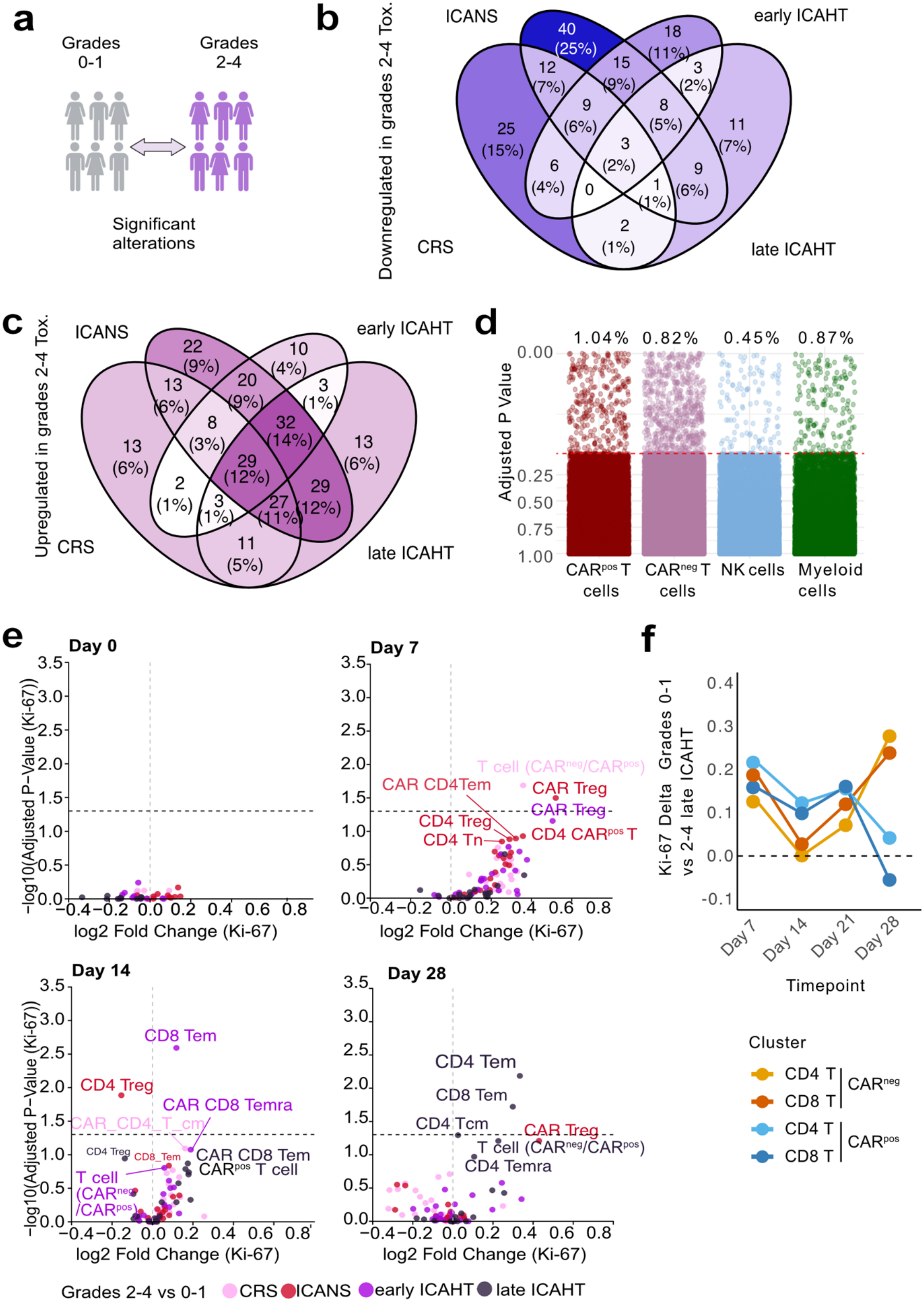
CAR^neg^ T cells are a major source of toxicity-associated immune alterations and show a proliferative program with toxicity-specific kinetics. **(a)** Schematic of the limma-based differential feature analysis comparing patients with mild toxicity (grade 0-1) and severe toxicity (grade 2-4) for CRS, ICANS, early ICAHT and late ICAHT. **(b-c)** Overlap of downregulated (b) and upregulated (d) protein-level immune alterations shared across CRS, ICANS, early ICAHT and late ICAHT. To identify shared protein-level trend in toxicity, features were collapsed by marker and panel (ignoring cluster identity), and a P-value cutoff of 0.1 was applied. **(e)** Volcano plots of Ki-67 differential expression in T cell subsets at indicated time points. The x axis shows log2 fold change for severe versus mild toxicity, with positive log2 fold change indicating higher Ki-67 expression in severe toxicity. The y axis shows -log10 adjusted P value. **(f)** Delta of frequency of Ki-67-positive cells between severe and mild late ICAHT across CAR^pos^ T cells and CAR^neg^ T cell compartments over time. All group comparisons of the figure were performed using linear models with empirical Bayes moderated t-tests (limma), fitted separately for each toxicity and time point. P values were adjusted using the Benjamini-Hochberg false discovery rate method; features with adjusted P < 0.05 were considered significantly altered.

Stratifying per immune compartment, altered immune features were identified in the CAR^pos^ T cell fraction (1.04%), the CAR^neg^ T cell fraction (0.82%), as well as in the NK cell (0.45%) and myeloid population (0.87%). Importantly, next to expected alterations in the CAR^pos^ T and myeloid population, we identified the CAR^neg^ T cell population as a major contributor to therapy-associated toxicity (Fig. 3d, Extended Data Fig. 5a,b).

Severe CRS, ICANS, and early ICAHT were all associated with an increase in frequency of CAR^pos^ CD8^+^ and, to a lesser extent, CAR^pos^ CD4^+^ T cells among all T cells, particularly at the time of toxicity onset (Extended Data Fig. 6a,c). This dynamic change of CD8 to CD4 ratio was mirrored in CAR^neg^ T cells, however, based on a decrease of CD4^+^ T cell frequency (Extended Data Fig. 6b,d). Overall, we identify higher proliferation in CAR^pos^ and CAR^neg^ CD8 T cells compared to CD4^+^ T cells as an underlying factor for ratio dynamics (Extended Data Fig. 6e-g); we note this reflects relative proliferative rate and CD8:CD4 composition, not quiescence of the CD4 compartment, whose toxicity-specific functional reprogramming is dissected below. Toxicity-specific kinetics of Ki-67 expression peaked at day 7 for CRS and ICANS, at day 7 to 14 for early ICAHT, and at day 28 for late ICAHT, with the day-28 peak most pronounced in CAR^neg^ T cells (Fig. 3e,f), implicating bystander T cells as the dominant contributors to sustained cytopenia. Therefore, CRS, ICANS and ICAHT share a CD8-dominating composition and a proliferative program whose compartmental source shifts over time, from CAR^pos^-predominant at onset to CAR^neg^-predominant in late ICAHT.

### A pre-existing cytotoxic CD4⁺ Tem program and proinflammatory host environment precedes severe ICANS

Given the early onset of CRS and ICANS and to understand the role of the host environment to these toxicities, we dissected immune alterations present before CAR T cell infusion until day 7 after infusion. At apheresis, CD4^+^ effector memory (Tem) cells from patients who subsequently developed grade 2-4 ICANS displayed a skewing towards effector-like and cytotoxic phenotype when compared to patients with mild neurotoxicity (Fig. 4a, Extended Data Fig. 7b,c). These cells showed significantly elevated expression of T-bet, 2B4, and CX3CR1 - molecules of cytotoxic Th1 differentiation and terminal effector commitment^17–21^, alongside significantly reduced CD27 and CD127 expression, which define the transition from central memory to terminally differentiated effector states^22–24^. Post-infusion, CAR^pos^ CD4^+^ T cells in patients with severe ICANS showed significantly elevated T-bet, GZMB, and Eomes at day 7 (Fig. 4a, Extended Data Fig. 7c,d), indicating that the Th1 state at apheresis is recapitulated not only in the CAR^neg^ CD4 T cells at day 7 but also in the manufactured CAR^pos^ T cell product. Correlation analysis confirmed strong associations between apheresis CD4^+^ Tem expression signatures and peak clinical ICANS grade (Fig. 4b). Comparable alterations were also detected in the CD8^+^ T cell compartment (Extended Data Fig. 7b,d). In contrast, no significant associations were observed between apheresis immune profiles and subsequent CRS severity (Extended Data Fig. 7e).

**Figure 4:**
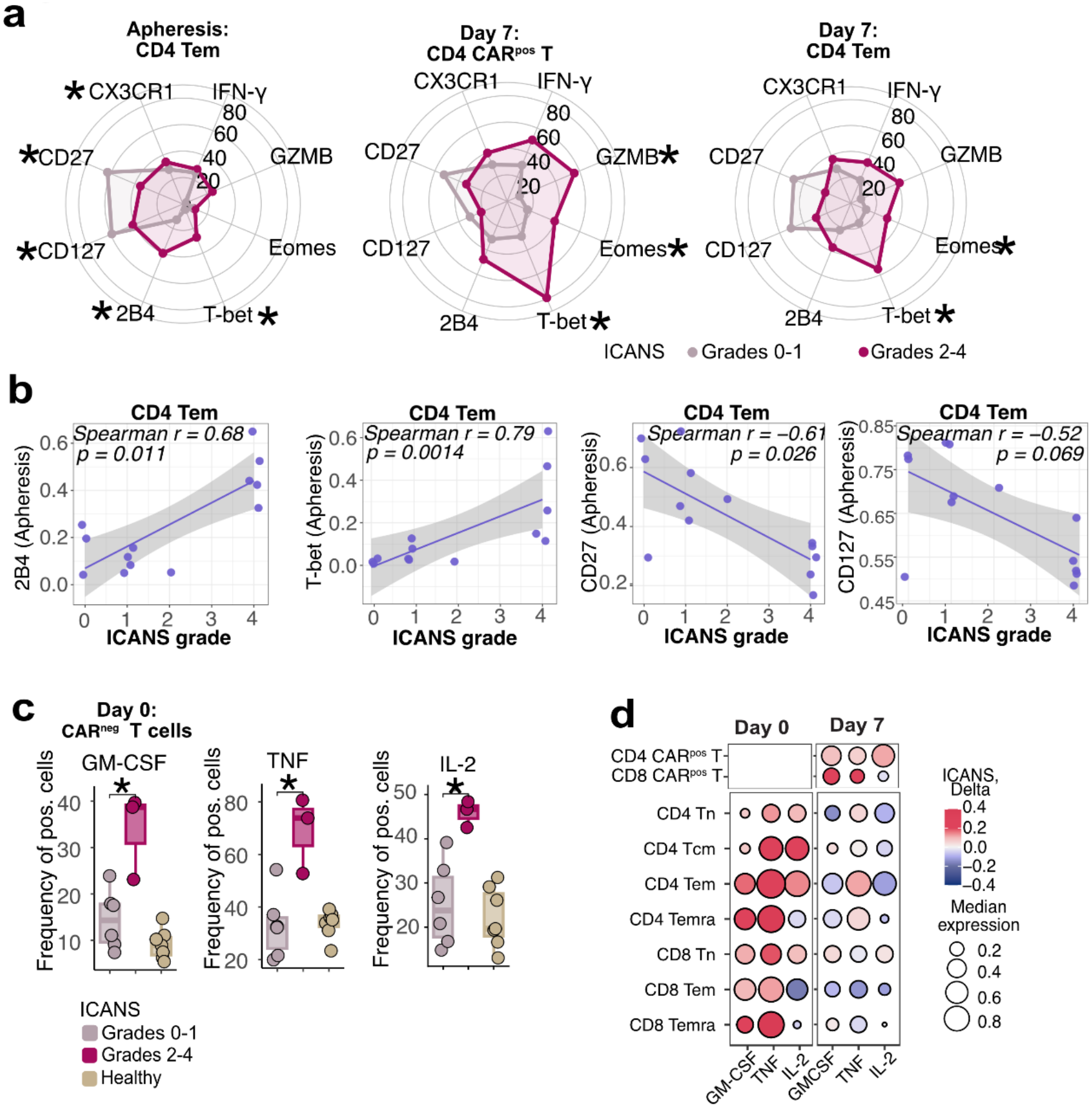
A pre-existing cytotoxic CD4⁺ Tem program and proinflammatory environment precedes severe ICANS. **(a)** Radar plots showing median molecule expression in CD4^+^ effector memory (Tem) and CAR^pos^ CD4^+^ T cells at indicated time points, grouping patients who developed mild ICANS (grade 0-1) vs. severe ICANS (grade 2-4). Asterisks denote significant differences between groups. **(b)** Spearman correlations between clinical ICANS peak grade and CD4^+^ Tem expression of 2B4, T-bet, CD27 and CD127 at apheresis. Lines show fitted trends with shaded confidence intervals. **(c)** Frequencies of GM-CSF, TNF and IL-2 expressing T cells in patients with mild and severe ICANS and healthy donors. Boxes show the median and interquartile range, whiskers indicate 1.5 times the interquartile range and points represent individual samples. **(d)** Dot heatmap showing cytokine expression across CAR^neg^ and CAR^pos^ T cell subsets at day 0 and 7. Dot size indicates median expression and color indicates the delta of frequency of cytokine-positive cells between severe and mild ICANS. Group comparisons, unless otherwise indicated, were performed using limma linear models with empirical Bayes moderated t-tests and Benjamini-Hochberg correction. Correlations used Spearman rank coefficients. Asterisks denote adjusted P < 0.05.

Moreover, proinflammatory circulating T cell states at day 0 prior to infusion were linked with subsequent development of severe ICANS. CAR^neg^ T cells demonstrated significantly increased expression of TNF, GM-CSF, IL-2 across most CAR^neg^ T cell subsets (Fig. 4c,d, Extended Data Fig. 8a), consistent with a broad proinflammatory environment pre-CAR T infusion. By day 7 post-infusion, this signature vanished in CAR^neg^ T cells but emerged in CAR^pos^ T cell populations, indicating CAR^pos^ T cells as the main driver during ICANS onset. This pattern was similarly demonstrated in the independent cohort 2 (Extended Data Fig. 2d).

In the myeloid compartment at day 0, the expression of CD127 or CD16 was altered in patients with later ICANS and CRS (Extended Data Fig. 8c), both consistent with primed proinflammatory myeloid states at infusion^25,26^. Moreover, myeloid cells from patients with severe CRS and ICANS exhibited a shift towards a migratory and proliferative phenotype (Extended Data Fig. 8b,d-e). CCR6 and CD62L was upregulated in plasmacytoid dendritic cells (pDCs) in severe CRS and ICANS respectively, suggesting increased trafficking from blood to lymphoid and inflamed tissues^27^ (Extended Data Fig. 8e). CXCR5 expression was significantly upregulated in intermediate monocytes in CRS and ICANS, and in conventional dendritic cells (cDCs) in severe ICANS (Extended Data Fig. 8d). Of note, CXCR5 has a role in monocyte migration toward CXCL13-rich lymph nodes and potentially in the CNS, where CXCL13 expression has been reported in neuroinflammatory conditions^27–29^. These findings indicate that myeloid cells acquire a pro-migratory profile post-CAR T infusion in severe CRS and ICANS.

Together, ICANS is in part already predetermined at apheresis and pre-infusion with a proinflammatory host environment priming for subsequent toxicity.

### A cytotoxic and bone marrow-tropic CAR^neg^ T cell switch underlies early ICAHT

Whereas CRS and ICANS were characterized by early inflammatory and migratory immune signatures, early ICAHT was associated with a progressive cytotoxic immune reprogramming (Fig. 5a-d, Extended Data Fig.9a-m). Specifically, expression of GZMB, PERF, and IFN-γ was significantly increased in total T cells (day 14), while the helper cytokine IL-2 showed a significant downregulation in patients who developed grade 2-4 early ICAHT (Fig. 5a,b, Extended Data Fig. 9a,h).

**Figure 5:**
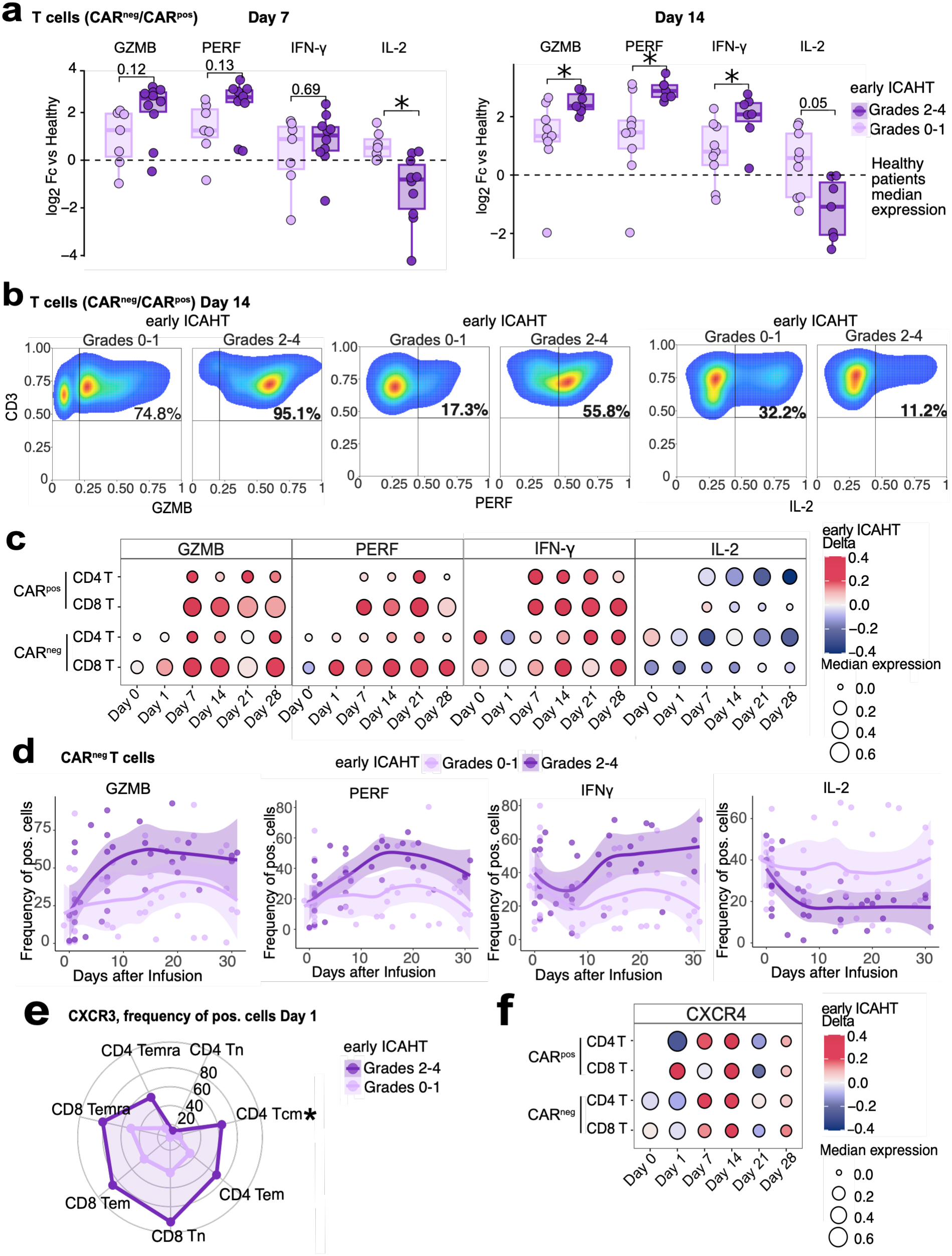
Enhanced cytotoxicity and IFN-γ production with reduced helper function in CAR^neg^ T cells underlies early ICAHT. **(a)** Log2 fold change versus healthy reference expression for GZMB, PERF, IFN-γ and IL-2 in total T cells, including CAR^pos^ and CAR^neg^ T cells, at days 7 and 14 after infusion, stratified by early ICAHT severity. The dashed line indicates the healthy reference median. Boxes show the median and interquartile range, whiskers indicate 1.5 times the interquartile range and points represent individual samples. **(b)** Representative day 14 biaxial density plots showing GZMB, PERF and IL-2 expression in total T cells from patients with mild early ICAHT (grade 0-1) or severe early ICAHT (grade 2-4). **(c)** Dot heatmap of GZMB, PERF, IFN-γ and IL-2 expression across CAR^pos^ and CAR^neg^ CD4^+^ and CD8^+^ T cells at indicated time points. Dot size indicates median expression and color indicates the delta of frequency of cytokine-positive cells between severe and mild early ICAHT groups. **(d)** Longitudinal plots showing frequencies of GZMB-, PERF-, IFN-γ- and IL-2-expressing CAR^neg^ T cells after infusion, stratified by early ICAHT severity. Lines show smoothed trends and shaded bands indicate the associated confidence interval. **(e)** Radar plot showing frequency of CXCR3-positive cells at day 1 across CAR^neg^ T cell subsets in patients with mild or severe early ICAHT. The asterisk marks a significant difference between severity groups. **(f)** Dot heatmap of CXCR4 expression across CAR^pos^ and CAR^neg^ CD4^+^ and CD8^+^ T cells at indicated time points. Dot size indicates median expression and color indicates the delta of frequencies of CXCR4-positive cells between severe and mild early ICAHT groups. Group comparisons, unless otherwise indicated, were performed using limma linear models with empirical Bayes moderated t-tests and Benjamini-Hochberg correction. Displayed P values and asterisks indicate adjusted P values, with asterisks denoting adjusted P < 0.05.

This switch was apparent in both CAR^pos^ and CAR^neg^ T cells (Fig. 5c), showing a dynamic evolution post-infusion (Fig. 5d). Loss of helper function indicated by IL-2 downregulation was pronounced at day 7 in CAR^neg^ CD4^+^ T cell subpopulations and was subsequently observed as a trend in CAR^pos^ CD4⁺ T cells at day 14 (Fig. 5c, Extended Data Fig. 9). Supportive, CD40L expression was detected at low levels (Extended Data Fig. 9i-m). Interestingly, a significant upregulation of CXCR3 in CAR^neg^ CD4^+^ Tcm cells at day 1 was one of the earliest detectable indicators of CD4^+^ T cell skewing (Fig. 5e), correlating with subsequent IFN-γ expression increase (Extended Data Fig. 9f).

The coordinated helper-to-cytotoxic T cell reprogramming specifically for CD4^+^ T cells – gain of GZMB/PERF/IFN-γ alongside loss of IL-2/CD40L expression – defines a functional program in which CAR^neg^ T cells are a primary locus of immune effector shift.

Notably, the bone marrow homing receptor CXCR4 was significantly increased in CAR^neg^ T cell subset at day 7, trending in both CAR^pos^ and CAR^neg^ T cell compartments at day 14 (Fig. 5f, Extended Data Fig.9n), implicating active T cell migration to the bone marrow niche, consistent with the previously documented role of CXCR4-mediated CAR^pos^ T cell transmigration in hematotoxicity^15,30^. Concurrent upregulation of cytotoxic effector programs and bone marrow-tropic chemokine receptor in CAR^neg^ T cells, in the context of immune cells trafficking through the hematopoietic system, suggests that GZMB, PERF, and IFN-γ produced by cytotoxic CAR^neg^ T cells directly impairs hematopoietic stem and progenitor cell (HSPC) function.

### CAR^neg^ Th1 polarization and CD47 retention distinguish late ICAHT progression from cytopenia resolution

Late ICAHT - neutropenia arising or persisting beyond day 30 - was linked to prolonged Th1 polarization and signatures for impaired immune clearance in CAR^neg^ T cells (Fig. 6). At day 28, patients who developed severe late ICAHT had not previously experienced severe early ICAHT; conversely, all patients who experienced severe early ICAHT did not develop severe late ICAHT (Extended Data Fig. 10a). Day 28 was thus analyzed as a critical time point distinguishing late cytopenia onset from early cytopenia resolution.

**Figure 6:**
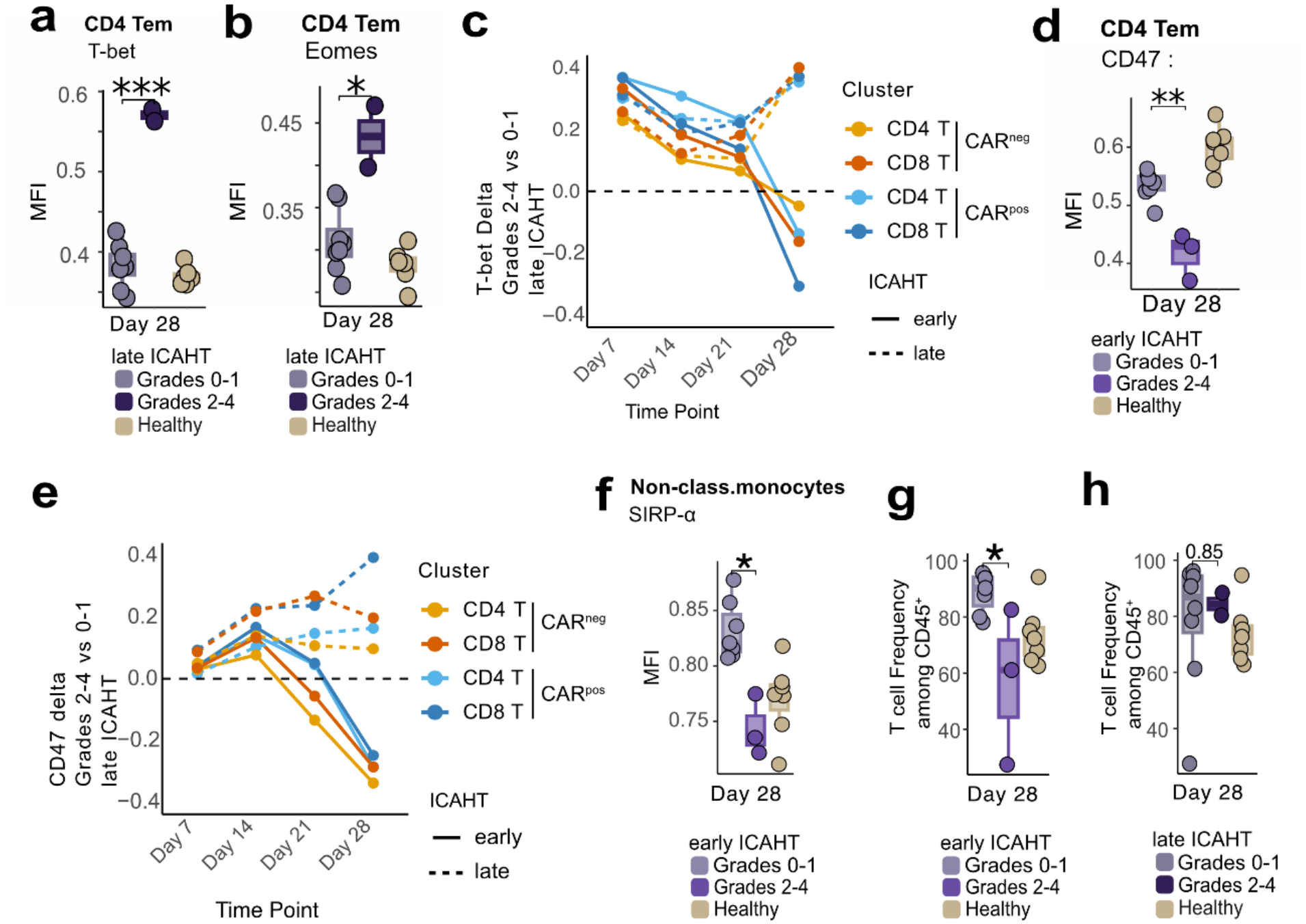
CAR^neg^ Th1 polarization and CD47 retention distinguish late ICAHT progression from cytopenia resolution. **(a,b)** Expression of T-bet **(a)** and Eomes **(b)** in CD4^+^ Tem cells at day 28 from patients with mild late ICAHT (grade 0-1), severe late ICAHT (grade 2-4) and healthy donors. Expression is shown as median scaled fluorescence intensity (MFI). **(c)** Delta of frequency of T-bet positive cells in CAR^pos^ and CAR^neg^ CD4^+^ and CD8^+^ T cells between severe and mild toxicity groups at indicated time points, shown separately for early and late ICAHT. **(d)** Expression of CD47 in CD4^+^ Tem cells at day 28 from patients who developed severe early ICAHT but not severe late ICAHT, mild early ICAHT and healthy donors. **(e)** Delta of frequency of CD47-positive cells in CAR^pos^ and CAR^neg^ CD4^+^ and CD8^+^ T cells between severe and mild toxicity groups at indicated time points, shown separately for early and late ICAHT. **(f)** Expression of CD172a/SIRPα in non-classical monocytes at day 28 from patients with mild or severe early ICAHT and healthy donors. **(g)** Total T cell frequency at day 28 in patients stratified by early ICAHT severity **(h)** or late ICAHT severity, together with healthy donors. Boxes show the median and interquartile range, whiskers indicate 1.5 times the interquartile range and points represent individual samples. Asterisks denote significant differences between indicated groups. Group comparisons, unless otherwise indicated, were performed using limma linear models with empirical Bayes moderated t-tests and Benjamini-Hochberg correction. Asterisks denote adjusted P < 0.05.

Post-infusion T-bet expression trended towards upregulation across both CAR^pos^ and CAR^neg^ T cell subsets in both early and late severe ICAHT, with a distinct pattern at day 28: T-bet and the closely related Th1 transcription factor Eomes were significantly upregulated in total T cells and specifically CD4^+^ Tem cells in patients developing severe late ICAHT (Fig. 6a,b,c, Extended Data Fig. 10b-d). Notably, this upregulation was more pronounced in CAR^neg^ subsets than in CAR^pos^ T cells. In contrast, there was a trend towards downregulation with resolving early ICAHT. Consistent with this cytotoxic effector state, 2B4 expression^20^ was significantly increased in T cells at day 28 in severe late ICAHT (Extended Data Fig. 10e). Taken together, CAR^neg^ T cells at day 28 form a cytotoxic and Th1-polarized unit, pointing to a systemic rather than CAR-restricted effector reprogramming in severe late ICAHT.

The anti-phagocytic “don’t-eat-me” signal CD47^31,32^ emerged as a key differentiator between late ICAHT progression and early ICAHT resolution. CD47 was high in both CAR^pos^ and CAR^neg^ T cell populations - particularly CD4^+^ Tem cells - at day 28 in patients who subsequently developed severe late ICAHT, while it was significantly downregulated in patients with resolving early ICAHT (Fig. 6d-e, Extended Data Fig. 10f). Concomitantly in early ICAHT, CD47’s counter-receptor CD172a (SIRPα) was significantly reduced in non-classical monocytes at day 28 (Fig. 6f), and total T cell frequency was significantly lower in this group (Fig. 6g). These findings implicate coordinated downregulation of the CD47-SIRPα axis on T cells and monocytes as a mechanism enabling phagocytic clearance of cytotoxic T cells, thereby resolving the chronic inflammation underlying early ICAHT^32,33^.

## Discussion

In this study we applied high-dimensional longitudinal single-cell profiling to systematically dissect the immune programs underlying CRS, ICANS, and both early and late ICAHT in patients treated with anti-CD19 CAR T cell therapy. Integrating more than 4,404 immune features across 12 time points, we challenge the current concept of CAR^pos^ T cell-driven toxicity and establish that CAR^neg^ T cells are not merely passive bystanders but are active and functionally distinct contributors to each of the four toxicity types investigated. These cells encode predictive information at apheresis, maintain a proinflammatory tone at the time of infusion, and acquire cytotoxic programs coupled to bone marrow-tropic receptor upregulation in early ICAHT. In late ICAHT, they sustain Th1-polarized states that perpetuate cytopenia. Collectively, these findings reframe the immunopathological model of CAR T cell therapy-associated toxicities to encompass the entire immune ecosystem – both transduced and non-transduced compartments – and identify novel biomarkers and therapeutic targets.

Ki-67 upregulation was a unifying feature of all four severe toxicities, but its kinetics were syndrome-specific: peaking at day 7 in CRS and ICANS, days 7–14 in early ICAHT, and day 28 in late ICAHT. This staggering mirrors clinical onset and is consistent with a model in which CARpos T cells sequentially recruit the CARneg compartment, first into the acute inflammatory states underlying CRS/ICANS and later into the more sustained cytotoxic programs associated with ICAHT. The day-28 peak is the most instructive: whereas earlier proliferation is shared across both compartments, by day 28 it is most pronounced in CARneg cells — the expected signature of sustained bystander activation, plausibly maintained by residual CARpos-derived cytokines and ongoing antigen exposure. This positions the CARneg compartment, rather than the CAR product itself, as a dominant contributor to second-month cytopenia, and supplies functional context for the non–antigen-specific T cell expansion reported after infusion.

The identification of a Th1-skewed, cytotoxic CD4^+^ Tem phenotype at apheresis as a strong predictor of severe ICANS is one of the most clinically actionable findings of this study, extending prior data that linked post-infusion cerebrospinal fluid cytokines with ICANS severity^34^. The effector and cytotoxic profile – high T-bet, 2B4, CX3CR1; low CD27, CD127– is consistent with a terminally differentiated, proinflammatory state^17,18,20^ that precedes the generation of highly inflammatory CAR^pos^ CD4^+^ T cells. This is mechanistically supported by a preclinical study demonstrating that CAR^pos^ T cells manufactured from naive and stem cell memory (Tscm) T cell subsets induce markedly less CRS while retaining superior long-term antitumor efficacy^35^, and by the finding that cytotoxic CAR^pos^ CD4^+^ T cells are detectable in the cerebrospinal fluid of patients experiencing ICANS^36^. Together, these data support that the differentiation status of the T cell input material at apheresis dictates both the CAR^pos^ T cell product quality and downstream toxicity risk.

Elevated baseline TNF, GM-CSF, and IL-2 expression in host CAR^neg^ T cells of patients who subsequently developed severe ICANS identifies an endogenous proinflammatory conditioning state that precedes and likely amplifies CAR^pos^ T cell-driven toxicity. While these cytokines are established mediators of CRS and ICANS pathogenesis^10,11^, their elevation in non-transduced T cells before infusion – rather than in CAR^pos^ T cells – indicates that baseline immune activation beyond tumor burden alone lowers the threshold for cytokine storm. Notably, TNF and GM-CSF released by CAR^neg^ T cells are established activators of CNS microglia: Vinnakota et al. demonstrated that CAR^pos^ T cell-driven TNF and GM-CSF induce microglial activation via the TAK1-NF-κB pathway, directly linking the circulating inflammatory state to ICANS pathology in both preclinical models and patients^37^. At baseline, myeloid cells additionally show increased CD127 expression in patients with severe ICANS – consistent with functional priming of monocytes in inflammatory states^25^ – and elevated CD16 in severe CRS, a marker associated with a proinflammatory monocyte phenotype^26^. At day 7, myeloid cells gain a pro-migratory phenotype: pDCs upregulate CCR6, potentially driving migration via the CCR6-CCL20 axis to amplify local inflammatory cytokine production^27,28^, in addition to CD62L-mediated monocyte recruitment to lymphoid tissues^29^ and CXCR5-driven trafficking toward CXCL13-rich environments. Notably, CXCL13 is produced within the CNS under inflammatory conditions and has been reported in neuroinflammation, potentially explaining monocyte and immune cell migration into the CNS and their contribution to neurotoxicity^29^. Clinically, the elevated baseline CAR^neg^ T cell cytokine signature raises the possibility that prophylactic inhibition of GM-CSF signaling – an approach that reduces CRS and neuroinflammation without impairing CAR^pos^ T cell efficacy in preclinical models^38^ – may be most effective when stratified to patients with pre-infusion inflammatory signatures.

CAR^neg^ T cell cytotoxic reprogramming strongly implicates non-transduced T cells in early ICAHT pathophysiology, extending and refining the canonical CAR^pos^ T cell-centric model. The progressive upregulation of GZMB, PERF, and IFN-γ in both compartments, peaking at day 14, identifies a broad cytotoxic program encompassing CAR^neg^ T cells as active hematopoietic stressors. IFN-γ is a well-established inhibitor of HSPC proliferation under chronic inflammatory conditions – murine models demonstrate that sustained IFN-γ exposure drives HSC exhaustion and myelosuppression^39,40^. Furthermore, single-cell RNA sequencing identified clonally expanded IFN-γ-expressing CD8^+^ T cells infiltrating the bone marrow as a key feature of prolonged cytopenia following CAR T cell therapy^41^, consistent with our peripheral blood findings. Concurrent upregulation of CXCR4 across CAR^neg^ and CAR^pos^ T cell subsets^30^ positions these cytotoxic cells for directed migration to the hematopoietic niche, where GZMB-mediated damage may impair HSPC reconstitution through mechanisms including direct cytotoxicity and DAMP-mediated stress^42^, and where peripheral blood cytokine levels are known to closely reflect the local bone marrow inflammatory environment^43^. The concomitant IL-2 downregulation in non-transduced CD4^+^ T cells may further impair Treg cell survival and suppressive function^44^, destabilising the IL-2-Treg cell axis that maintains HSC homeostasis^45^. This removes a critical brake on IFN-γ-mediated myelosuppression thereby amplifying the early ICAHT phenotype.

Late ICAHT is linked to a mechanistic continuity with early cytopenia through sustained Th1 effector activity, with a distinct molecular signature centered on T-bet, Eomes, and 2B4. T-bet and Eomes are co-expressed master regulators defining terminally committed IFN-γ-producing effectors^46^; consistent with ongoing effector function and continued hematopoietic stress. The CD47-SIRPα checkpoint emerges as a novel regulator of ICAHT resolution^32^. CD47 is a ubiquitously expressed “don’t-eat-me” signal that engages SIRPα on macrophages and monocytes to suppress phagocytic clearance^31,47^, and has been extensively characterized as a tumor immune-evasion mechanism^32^. Our data demonstrate that coordinated downregulation of CD47 on T cells – with concomitant reduction of CD172a (SIRPα) on non-classical monocytes – characterizes resolving early ICAHT. This suggests that physiological loss of this axis enables monocyte-mediated clearance of cytotoxic T cells, terminating the chronic inflammatory drive. Conversely, its sustained expression in patients progressing to late ICAHT implies a failure of this immune homeostatic mechanism, prolonging the survival of cytotoxic bystander T cells and perpetuating myelosuppression. Whether pharmacological modulation of the CD47-SIRPα axis– for instance with anti-CD47 antibodies– could therapeutically accelerate ICAHT resolution, warrants prospective investigation. However, CD47-SIRPα blockade is not lineage-selective and this strategy carries a risk for broad de-repression of the phagocytic checkpoint. Therefore, any therapeutic exploitation of this axis would need to balance accelerated clearance of pathogenic bystander T cells against the potential to exacerbate myeloid-driven inflammation and hematotoxicity. Notably, a mechanistically analogous role for CD47 has been described in GvHD: augmented CD47 expression on alloreactive donor T cells after allo-HCT impairs their phagocytic clearance and anti-CD47 antibody treatment restored macrophage-mediated T cell elimination and improved clinical outcomes in murine models^48^, suggesting that this checkpoint is a shared regulator of pathogenic T cell persistence across diverse immune complications.

This study has limitations. Although we had two independent cohorts derived from our center, cohort 2 covered only one time point. Thus, our cohorts constrain statistical power for subgroup analyses, warranting future independent multi-center studies. Direct confirmation of CAR^neg^ T cell bone marrow localization and the mechanistic pathways underlying cytotoxic reprogramming awaits dedicated functional studies. Importantly, a recent longitudinal single-cell atlas of BCMA-directed CAR^pos^ T cell therapy in multiple myeloma similarly identified non-transduced T cell immune signatures predicting outcome and toxicity^49^, supporting that CAR^neg^ T cell reprogramming represents a generalizable paradigm across CAR T cell therapy targets and malignancies.

Our applied systems immunology approach dissects the toxicity-specific immune contexture through the course of CD19-CAR T cell therapy. While CAR^pos^ T cells are recognized mediators of toxicity, our study uncovers dynamic reprogramming of CAR^neg^ T cells, which constitute the baseline cellular program that imprint subsequent CAR^neg^ T cell profiles, and emerge as key cytokine sources, predictive correlates, and significant contributors to immunopathology.

## Supporting information

Supplementary Table 1: Patient cohort and clinical data

Supplementary Table S2: Antibody panels

## Author contribution

Conceptualization and study design (BB, SA, SK, TW). Clinical cohort, sample collection and data annotation (AMSM, CCW, MPC, NW, OG, PH, SK, SMS, SR, TZ, VP, WM). Experimental data generation (AS, CA, CM, CU, ML, MMS, SK, SU, TW), analysis (FI, HB, JC, MK, ML, MM, MMS, MS, SA, TW, WH) and interpretation (BB, JC, MGM, ML, SA, SK, TW, WH, TZ). Visualisation and figures (JC, MK, MM, SA, SK, TW). Resources, funding and supervision (BB, SK, TZ). Manuscript writing original draft (BB, SA, SK, TW) and editing (all authors).

## Acknowledgements

TW was supported by the Berta-Ottenstein Programme of the Medical Faculty, University of Freiburg, the Max-Eder-Programme of the Deutsche Krebshilfe, the DKMS John Hansen Grant, and the CRC1479 (project Project ID: 441891347; P24). SK was supported by a FAN Excellence Fellowship (supported by the Swiss Cancer Research Foundation and the Schwab Seubert Foundation), by an ERC-FOR-ME grant from the University of Zurich, a Promedica attending physician fellowship, by the Jacques and Gloria Gossweiler Foundation, the Mertelsmann Foundation (MF2024017) and The LOOP Zurich (INTeRCePT Consortium). MGM and BB were supported by MACROCURE (Comprehensive Cancer Center Zurich).

## Online Methods

### Patient cohort and sample collection

Peripheral blood mononuclear cells (PBMCs) were collected from patients with relapsed or refractory (R/R) B cell lymphoma treated with anti-CD19 CAR T cell therapy at the University Hospital Zurich, Switzerland. Longitudinal sampling was performed at the following time points: relapse, holding, apheresis, bridging, lymphodepletion, day 0 (baseline before infusion), 1, 7, 14, 21, and 28 and 49 post-infusion. PBMCs from healthy donors were included as reference controls. Patients who received bridging therapy prior to CAR T cell infusion were included; Toxicities (CRS, ICANS, early ICAHT, late ICAHT) were graded according to established consensus criteria (ASTCT for CRS/ICANS; EHA/EBMT for ICAHT), ranging from grade 0 (absent) to grade 4 (most severe). All participants provided written informed consent. The study was approved by the local ethics committee (Cantonal Ethics Committee Zurich). Late ICAHT samples were collected independent of additional therapies.

### Spectral flow cytometry

High-parameter single-cell flow cytometry was performed on a Cytek Aurora 5L (Cytek Biosciences) spectral flow cytometer using three complementary panels encompassing 73 parameters in total: Panel 1 for comprehensive immune cell composition (major immune cell populations), Panel 2 for T and NK cell characterisation, and Panel 3 for functional cytokine expression profiling after ex vivo reactivation. Detailed antibody panel information is provided in Supplementary Table S2. Quality control of the Cytek Aurora was performed daily according to the manufacturer’s protocol. For downstream analysis, singlets and live CD45^+^ cells were gated using FlowJo v10 (BD Biosciences). Samples with viability below 10% or fewer than 500 live CD45^+^ cells were excluded. CAR^pos^ T cells were identified based on CAR expression detected by the binding of aCD19-Fc chimera protein (CAR detection reagent, Miltenyi Biosciences).

### Ex vivo reactivation of PBMCs

Cryopreserved PBMCs were thawed using Cryo thaw devices (Medax) and resuspended in RPMI-1640 supplemented with 10% fetal bovine serum (FBS; GIBCO), 1× l-glutamine (GIBCO), 1× penicillin-streptomycin (GIBCO), and 2 U ml^−1^ benzonase (Sigma-Aldrich). Cell counts were assessed using an automated cell counter (Bio-Rad). For cytokine profiling, 1 × 10^6^ cells were stimulated with 50 ng ml^−1^ phorbol 12-myristate 13-acetate (PMA; Sigma-Aldrich) and 500 ng ml^−1^ ionomycin (Sigma-Aldrich) in the presence of 1× Brefeldin A and 1× Monensin (both BD Biosciences) for 4h at 37°C. Surface antibody staining was performed in two sequential steps (15 min at 37°C for chemokine receptors, then 20 min at 4°C for all other surface antigens), followed by fixation and intracellular staining using the Foxp3 fixation/permeabilisation kit (Thermo Fisher Scientific).

### Data preprocessing and high-dimensional analysis

Raw flow cytometry data (.fcs files) were imported into R using the CATALYST package (v1.28.0), which provided a standardised workflow for data transformation, quality control, and visualisation. Data were transformed with an inverse hyperbolic sine (arcsinh) function with marker-specific cofactors: x′ₘ = arcsinh(xₘ / cₘ), where xₘ is the raw fluorescence intensity and cₘ is the marker-specific cofactor. To adjust for inter-sample technical variability and balance the influence of markers with different dynamic ranges, background subtraction and channel-based percentile normalisation were applied using the 99.9th percentile of each marker across the complete dataset. Unsupervised cell clustering was performed with FlowSOM^50^ applied to the full merged dataset to enable detection of rare populations; cluster annotations were manually validated against known marker combinations. Two-dimensional UMAP^51^ (Uniform Manifold Approximation and Projection; umap R package) embeddings were computed on the arcsinh-transformed, normalised data for visualisation purposes. For each sample, per-subset frequencies (as proportions of live CD45^+^ cells or of the relevant parent population) and median fluorescence intensity (MFI) values for each marker were extracted, yielding 4,404 immune features integrated with 26 clinical parameters as the primary analytical dataset.

### Statistical analysis

To identify immune features significantly associated with toxicity severity, limma-based linear modelling^52^ was applied comparing patients with severe toxicity (grade 2-4) to those with mild toxicity (grade 0-1) for each of the four toxicity types (CRS, ICANS, early ICAHT, late ICAHT) separately. Analyses were performed independently at each time point. For each immune feature, a linear model was fitted with toxicity grade group as the primary predictor. P values were adjusted for multiple testing using the Benjamini-Hochberg false discovery rate (FDR) procedure, applied per immune cell population to account for the hierarchical structure of the dataset. Features with adjusted p < 0.05 were considered significantly altered. For correlation analyses, Spearman rank correlations were computed. P values of less than 0.05 were considered statistically significant.

### Software and packages

All statistical analyses and data visualisation were performed in R (v4.3). Key R packages used in this study include: CATALYST, FlowSOM, FlowCore^53^, diffcyt^54^, limma, ggplot2, ggpubr, pheatmap and tidyr.

## Extended data

**Extended Data Figure 1:**
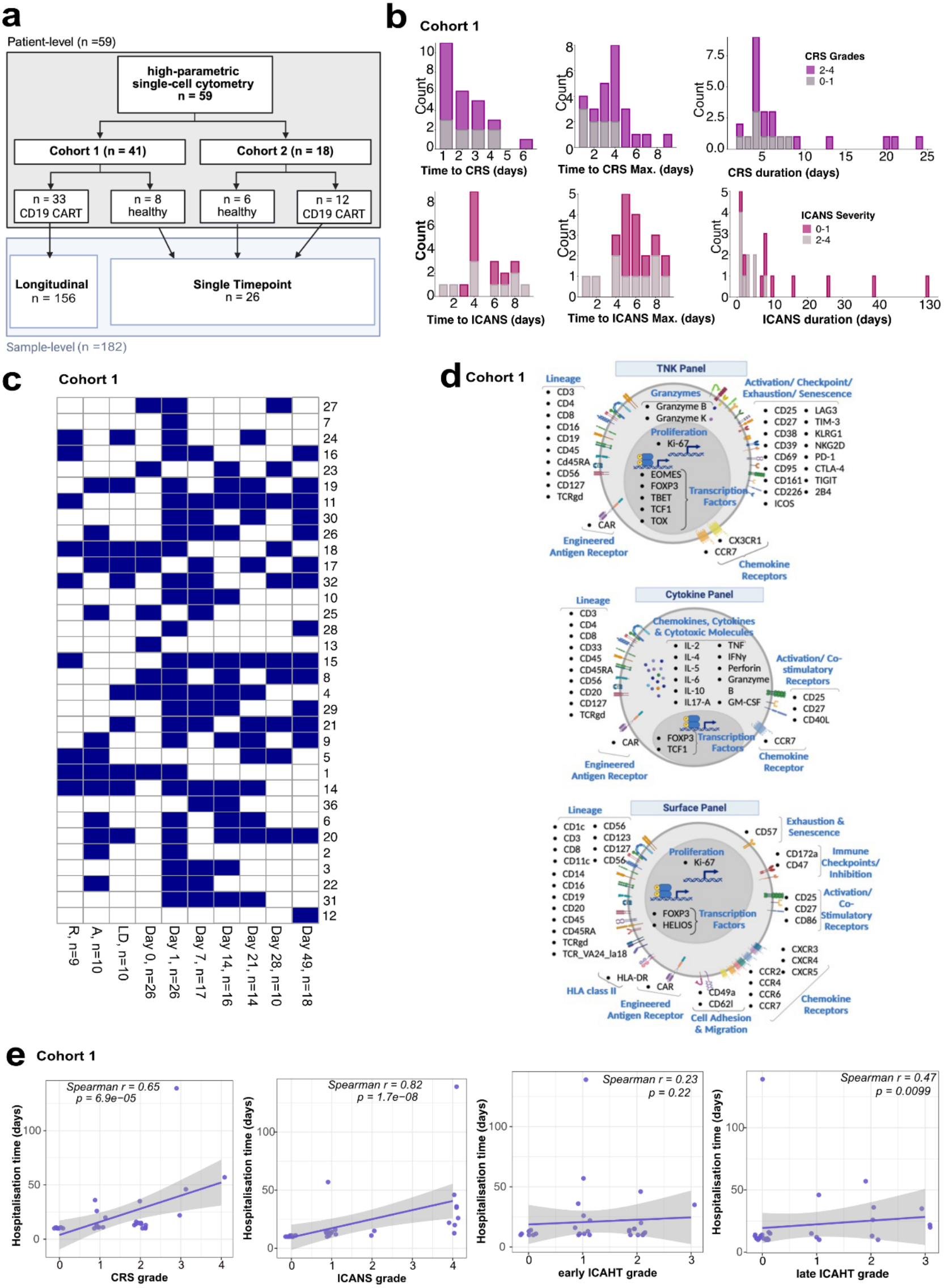
Toxicity onset, sampling strategy, and flow cytometry panel. (a)cohorts overview (b) Boxplots showing the time to CRS and ICANS onset, the time to maximum CRS and ICANS grade, and CRS and ICANS duration (days). (c) Overview of longitudinal sample collection across patients. (d) Flow cytometry panel listing all markers included in the analysis. (e) Spearman correlations between clinical Toxicity peak grade and hospitalisation time. Lines show fitted trends with shaded confidence intervals.

**Extended Data Figure 2:**
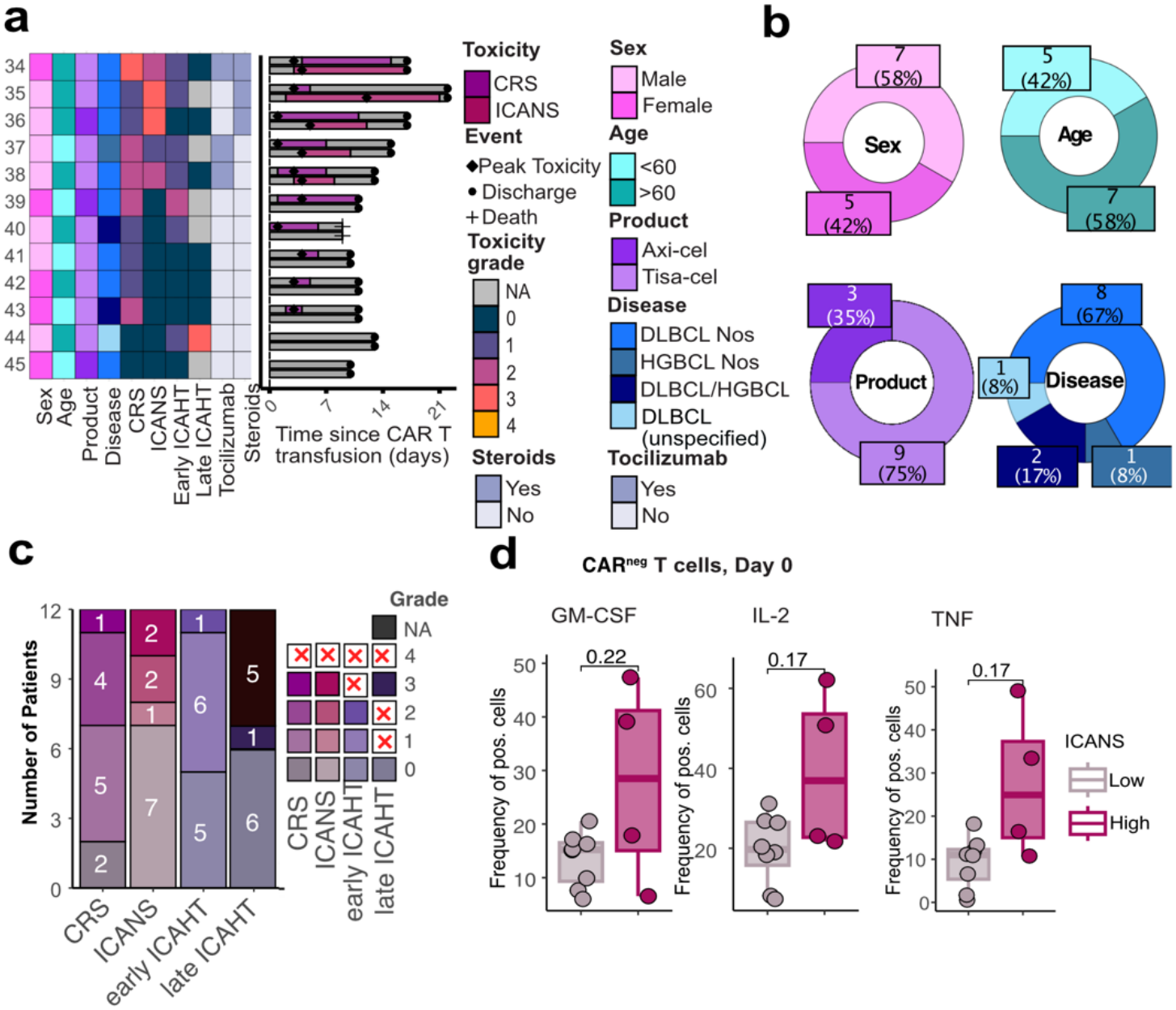
Clinical characteristics, toxicity profiles and baseline immune features of validation cohort 2. (a) Heatmap displaying demographic and clinical characteristics of each cohort 2 patient, together with a swimmer plot for cohort 2 summarizing hospitalization duration, clinical outcome (death or discharge) and the occurrence and duration of CRS and ICANS. (b) Distribution of cohort 2 patients by sex, age group, CAR^pos^ T cell product and lymphoma diagnosis. (c) Cohort 2 patient distribution across CRS, ICANS, early ICAHT and late ICAHT grades. (d) Baseline CAR^neg^ T cell frequencies of GM-CSF, TNF and IL-2 expression in patients with mild ICANS, patients with severe ICANS and healthy donors. Boxes show the median and interquartile range, whiskers indicate 1.5 times the interquartile range and points represent individual samples (cohort 2).

**Extended Data Figure 3:**
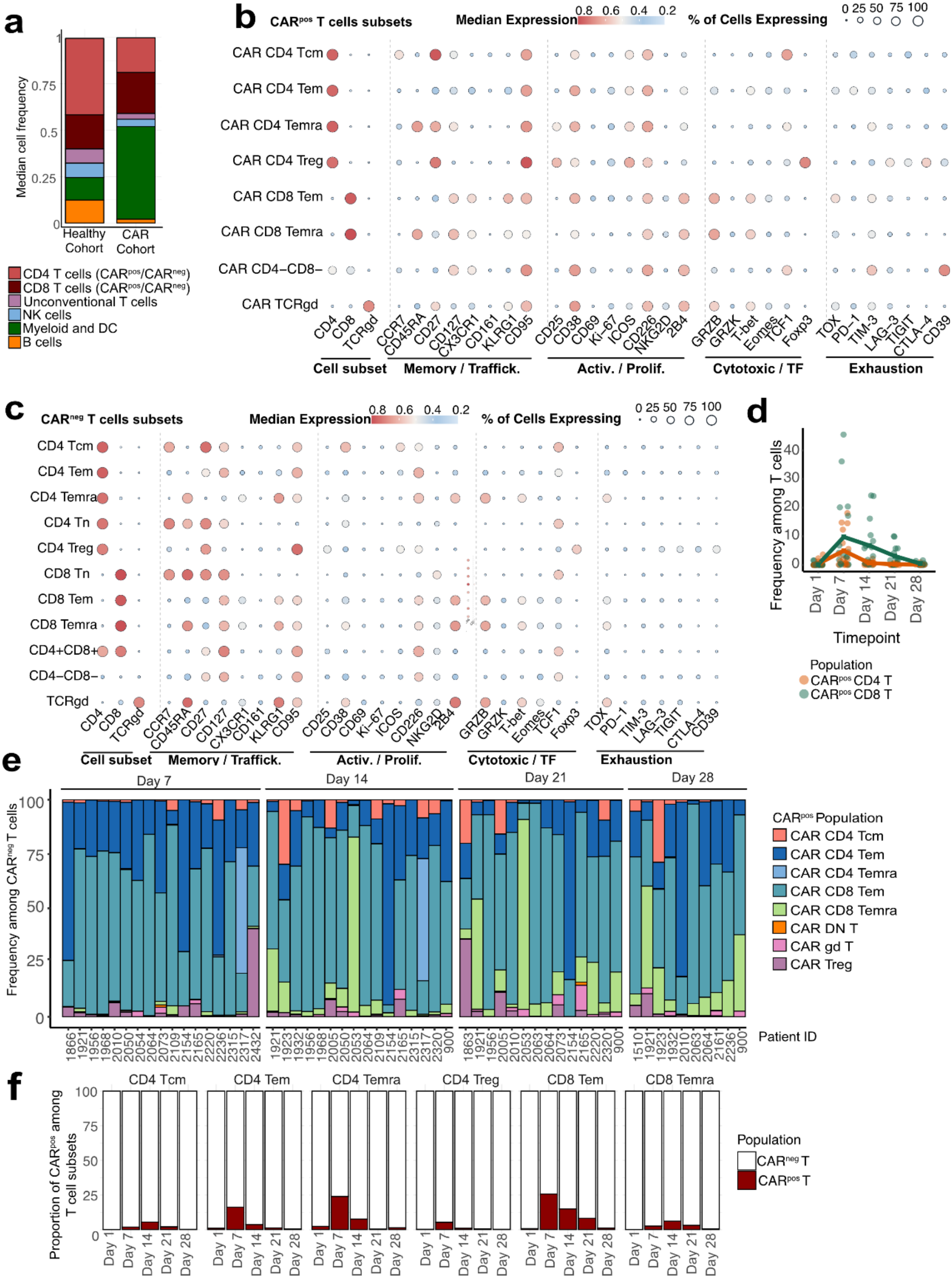
Expression profile and longitudinal dynamics of CAR T and endogenous T cell compartments. (a) Median frequency of main immune populations among CD45+ cells. (b) Expression signatures of CAR^pos^ T cell sub-populations. (c) Expression signatures of CAR^neg^ T cell sub-populations. (d) Linear plot showing frequency of CAR^pos^ T cells (CD8+ vs CD4+) over time among CD3+ T cells. (e) Barplot showing CAR^pos^ T cell composition over time stratified per patient. (f) Proportion of CAR^pos^ T cells among T cells subsets over time.

**Extended Data Figure 4:**
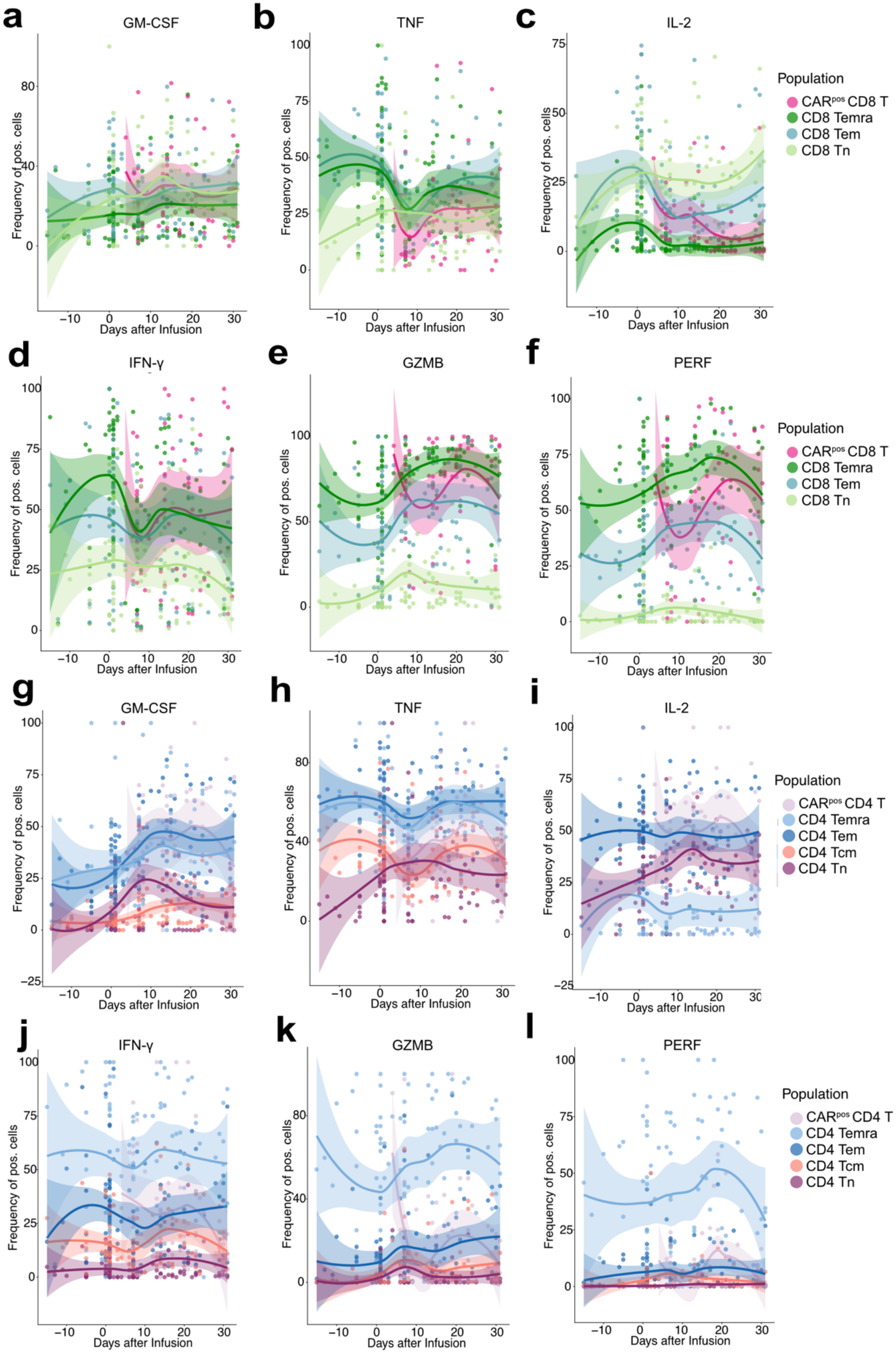
Longitudinal cytokine and effector-molecule expression in CD8+ and CD4+ T cell subsets. (a–f) Line plots showing the expression of (a) GM-CSF, (b)TNF, (c)IL-2 (d) IFN-γ, (e) GZMB and (f) PERF over time after infusion in CD8^+^ T cell subsets. Points represent individual samples. Solid lines show LOESS-smoothed trends, and shaded areas indicate the 95% confidence intervals of the fitted curves. (g–l) Line plots showing the expression of (g) GM-CSF, (h) TNF, (i) IL-2, (j) IFN-γ, (k) GZMB and (l) PERF over time after infusion in CD4^+^ T cell subsets. Points represent individual samples. Solid lines show LOESS-smoothed trends, and shaded areas indicate the 95% confidence intervals of the fitted curves.

**Extended Data Figure 5:**
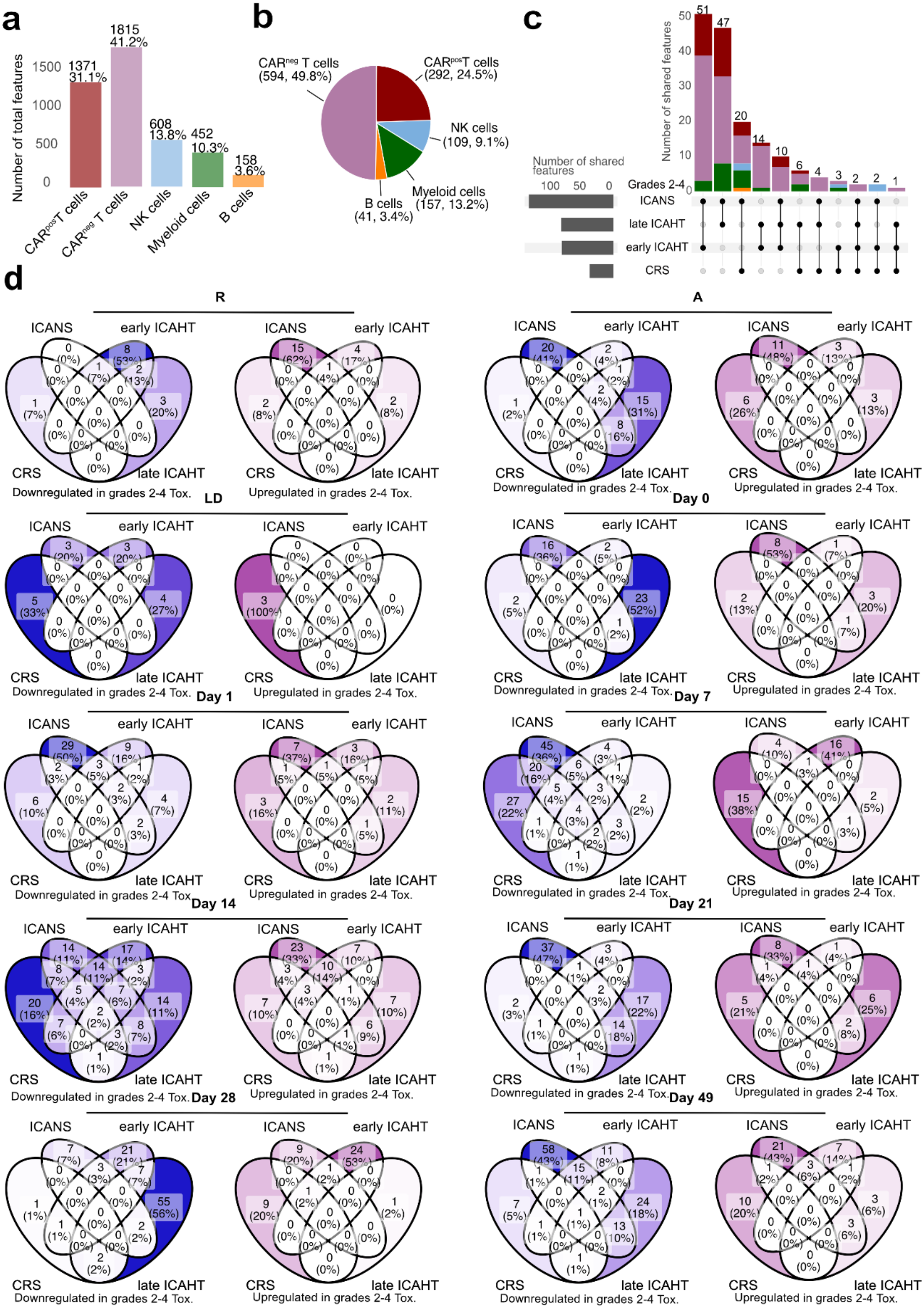
Shared significant alterations across different toxicities. (**a)** Number and percentage of analyzed immune features assigned to CAR^pos^ T cells, CAR^neg^ T cells, NK cells, myeloid cells and B cells. (**b)** Distribution of significantly altered immune features across immune compartments (c) Scheme showing, in the vertical axis, the number of immune significant alterations shared between different toxicities combination per immune compartment, and in the horizontal axis total shared significant alterations for toxicity. (d) Overlap of downregulated and upregulated protein-level immune alterations shared across CRS, ICANS, early ICAHT and late ICAHT stratified by time point.. To identify shared protein-level trend in toxicity, features were collapsed by marker and panel (ignoring cluster identity), and a P-value cutoff of 0.1 was applied.

**Extended Data Figure 6:**
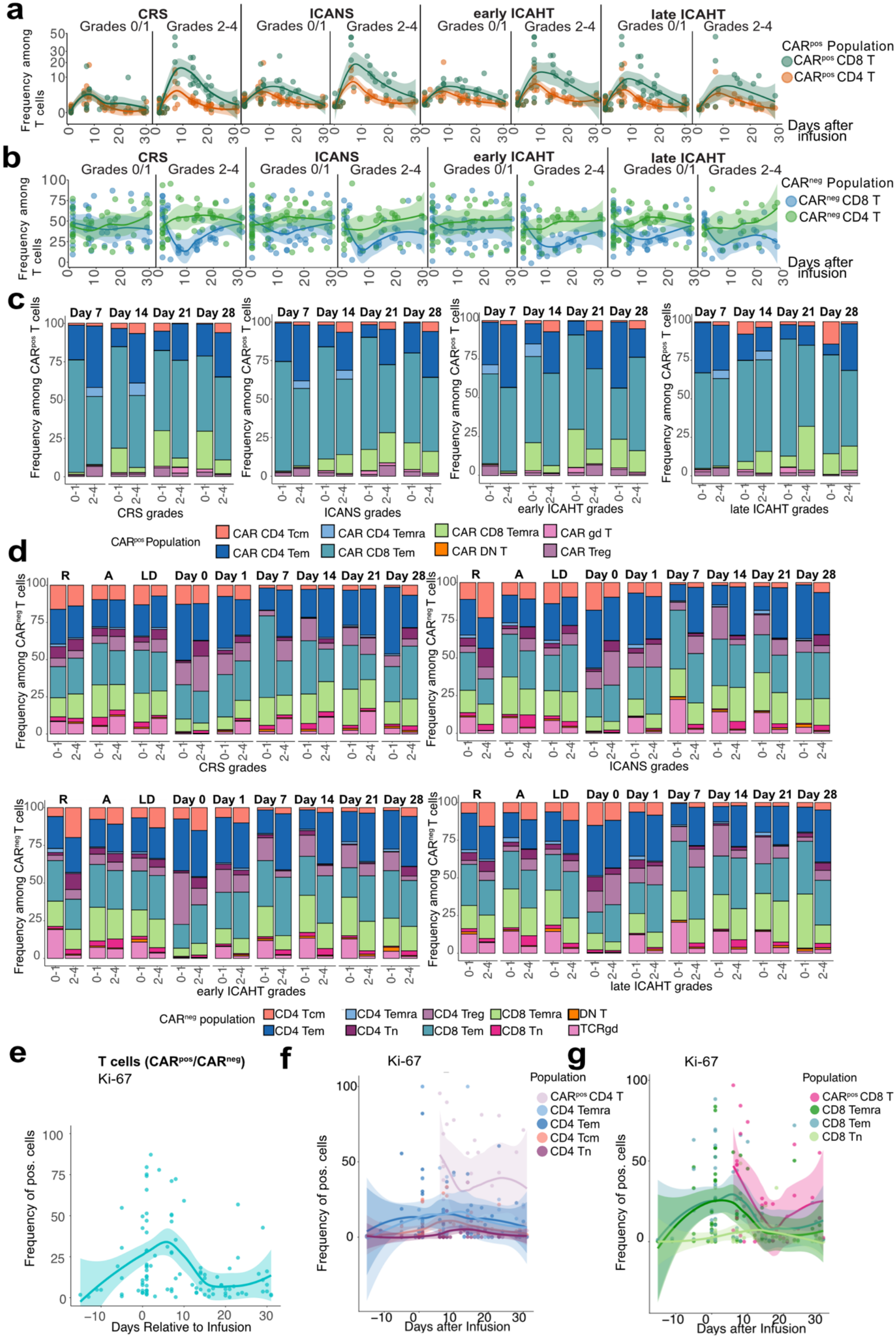
The CD8+ to CD4+ T cell ratio increases in severe toxicity across CAR^pos^ and CAR^neg^ compartments. (a) Line plots showing the frequency of CD4^+^ and CD8^+^ CAR^pos^ T cells among T cells over time, stratified by toxicity severity (grades 0-1; grades 2-4). Points represent individual samples. Solid lines show LOESS-smoothed trends, and shaded areas indicate the 95% confidence intervals of the fitted curves. (b) Line plots showing the frequency of CD4^+^ and CD8^+^ CAR^ne**g**^ T cells among T cells over time, stratified by toxicity severity. Points represent individual samples. Solid lines show LOESS-smoothed trends, and shaded areas indicate the 95% confidence intervals of the fitted curves. (c) Bar plot showing CAR^pos^ T cell composition over time, stratified by CRS, ICANS, early ICAHT and late ICAHT severity. (d) Bar plot showing CAR^neg^ T cell composition over time, stratified by CRS, ICANS, early ICAHT and late ICAHT severity. (e)Frequency of Ki-67 positive T cells over time. Points represent individual samples. Solid lines show LOESS-smoothed trends, and shaded areas indicate the 95% confidence intervals of the fitted curves.(f) Frequency of Ki-67 positive cells over time among CD8^+^ T cell subsets. Points represent individual samples. Solid lines show LOESS-smoothed trends, and shaded areas indicate the 95% confidence intervals of the fitted curves. (g) Frequency of Ki-67 positive cells over time among CD4^+^ T cell subsets.Points represent individual samples. Solid lines show LOESS-smoothed trends, and shaded areas indicate the 95% confidence intervals of the fitted curves.

**Extended Data Figure 7:**
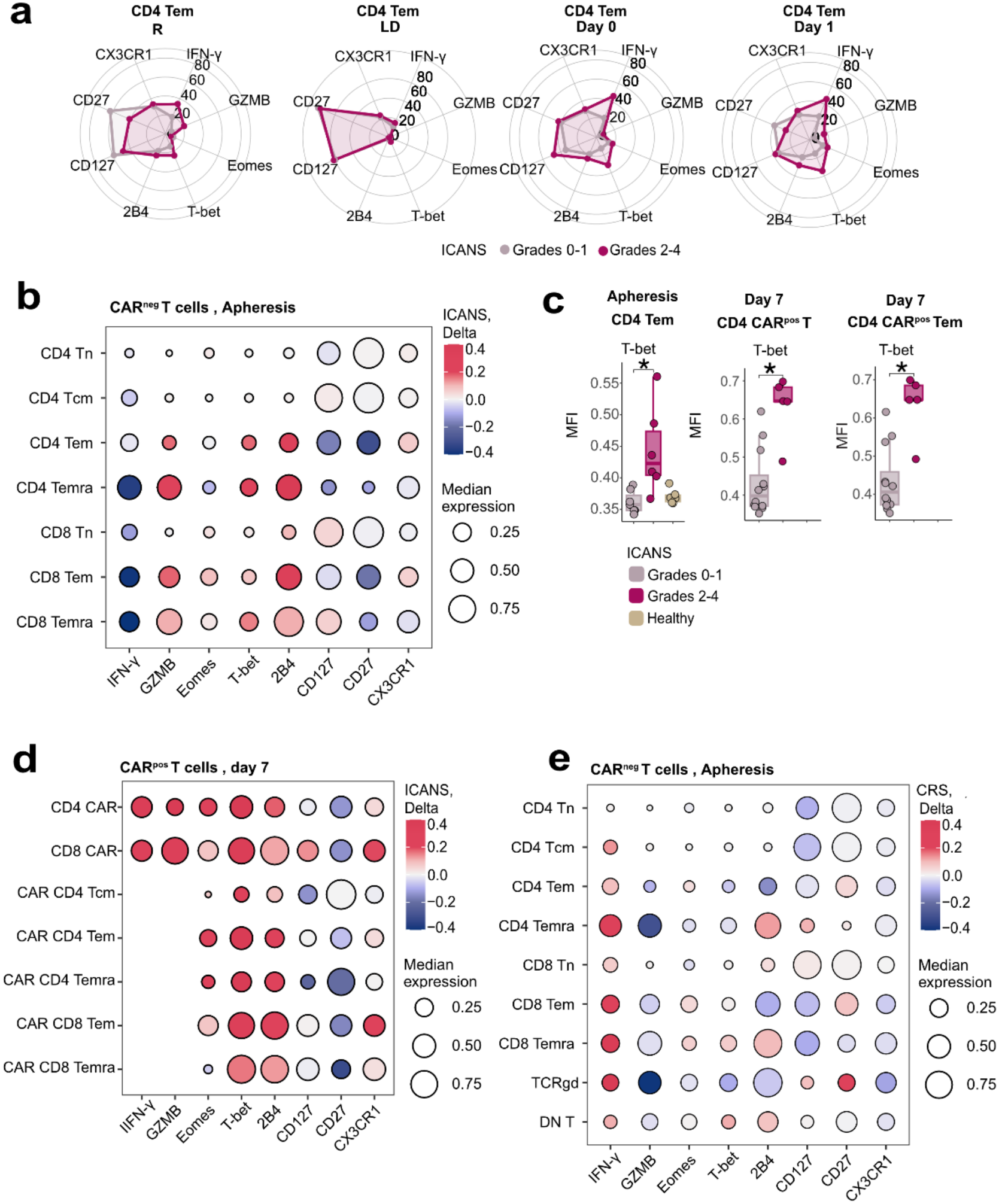
A pre-existing effector and cytotoxic profile in CAR^neg^ T cells at apheresis re-emerges in CAR^pos^ T cell subsets and CD8+ compartments of patients who develop severe ICANS. (a) Radar plots showing the expression of selected proteins in CD4^+^ Tem cells at different time points, stratified by ICANS severity (grades 0-1 versus grades 2-4). (b) Dot heatmap of different protein expression across CAR^neg^ CD4^+^ and CD8^+^ T cells at apheresis. Dot size indicates median expression and color indicates the delta of frequency of protein-positive cells between severe and mild ICANS groups. (c) Apheresis/Day 7 T-bet MFI in different CAR^neg^ and ^pos^ CD4+ T cells from patients with mild ICANS, patients with severe ICANS and healthy donors. Boxes show the median and interquartile range, whiskers indicate 1.5 times the interquartile range and points represent individual samples. (d)Dot heatmap of different protein expression across CAR^pos^ CD4^+^ and CD8^+^ T cells at day7. Dot size indicates median expression and color indicates the delta of frequency of protein-positive cells between severe and mild ICANS groups. (e) Dot heatmap of different protein expression across CAR^neg^ CD4^+^ and CD8^+^ T cells at apheresis. Dot size indicates median expression and color indicates the delta of frequency of protein-positive cells between severe and mild CRS groups. (a-e) Group comparisons, unless otherwise indicated, were performed using limma linear models with empirical Bayes moderated t-tests and Benjamini-Hochberg correction. Correlations used Spearman rank coefficients. Asterisks denote adjusted P < 0.05.

**Extended Data Figure 8:**
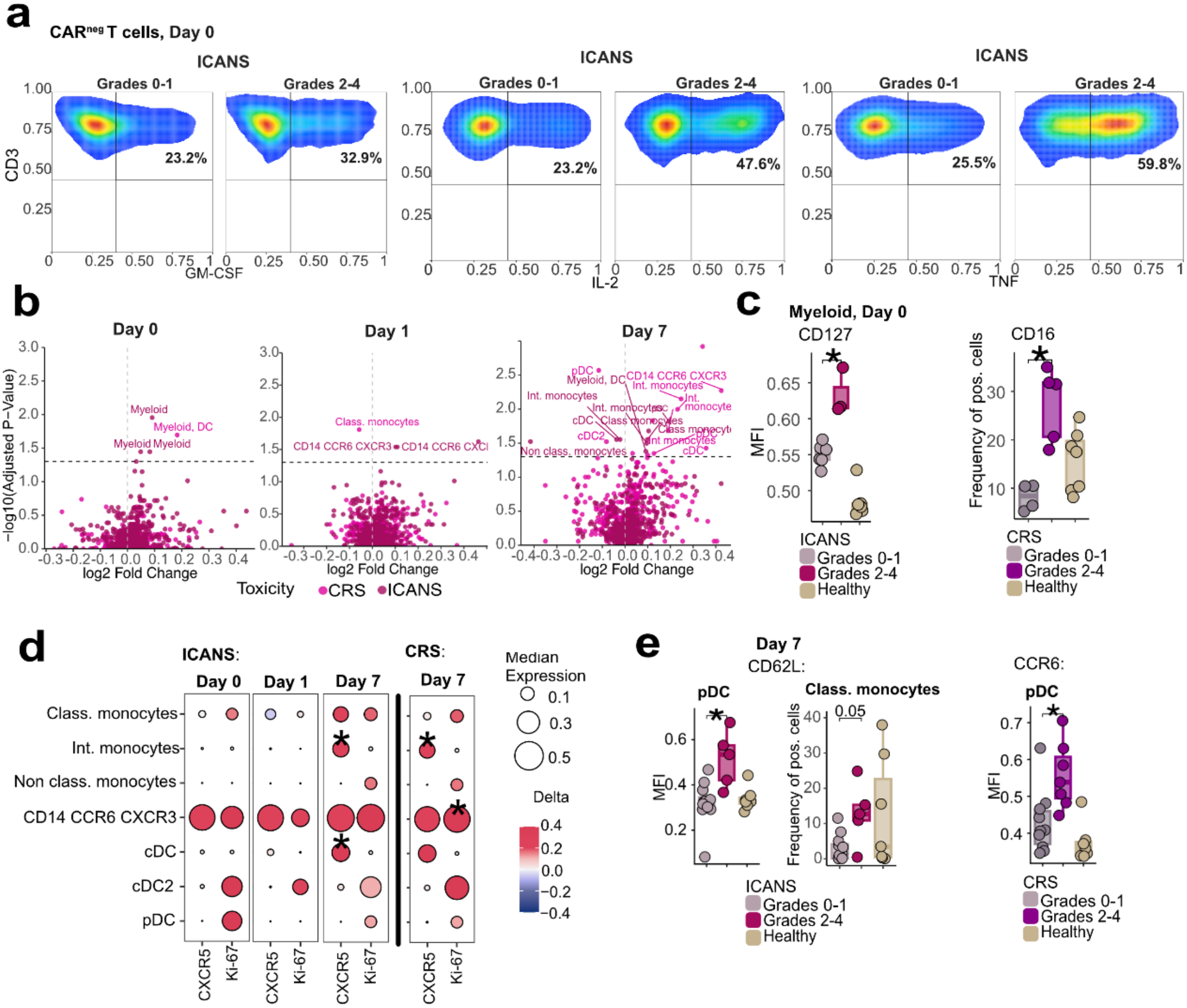
Severe ICANS and CRS are characterized by increased CXCR5 expression in monocytes and dendritic cells. (a) Representative day 0 biaxial density plots showing GM-CSF, IL-2 and TNF expression in total T cells (CAR^pos^ / CAR^neg^) from patients with mild ICANS (grades 0-1) or severe ICANS (grades 2-4). Percentages indicate marker-positive cells in the displayed gate. (b) Volcano plots of differential expression of myeloid cell features at day 0, days 1 and 7 after infusion. The x axis shows log2 fold change for severe versus mild toxicity, and the y axis shows -log10 adjusted P value; positive log2 fold change indicates higher expression in severe toxicity. (c) Boxplots showing CD127/CD16 frequency of positive cells in myeloid cells at baseline in mild (grade 0-1) versus severe (grade 2-4) CRS and ICANS. (d) Dot heatmap of CXCR5 and Ki-67 expression across Myeloid subsets at apheresis. Dot size indicates median expression and color indicates the delta of frequency of protein-positive cells between severe and mild ICANS and CRS groups. (e) Boxplots showing the expression of migratory receptors in myeloid cell subsets at day 0 in mild (grade 0-1) versus severe (grade 2-4) CRS and ICANS. Boxes show the median and interquartile range, whiskers indicate 1.5 times the interquartile range and points represent individual samples. (a-e) Group comparisons, unless otherwise indicated, were performed using limma linear models with empirical Bayes moderated t-tests and Benjamini-Hochberg correction. Asterisks denote adjusted P < 0.05.

**Extended Data Figure 9:**
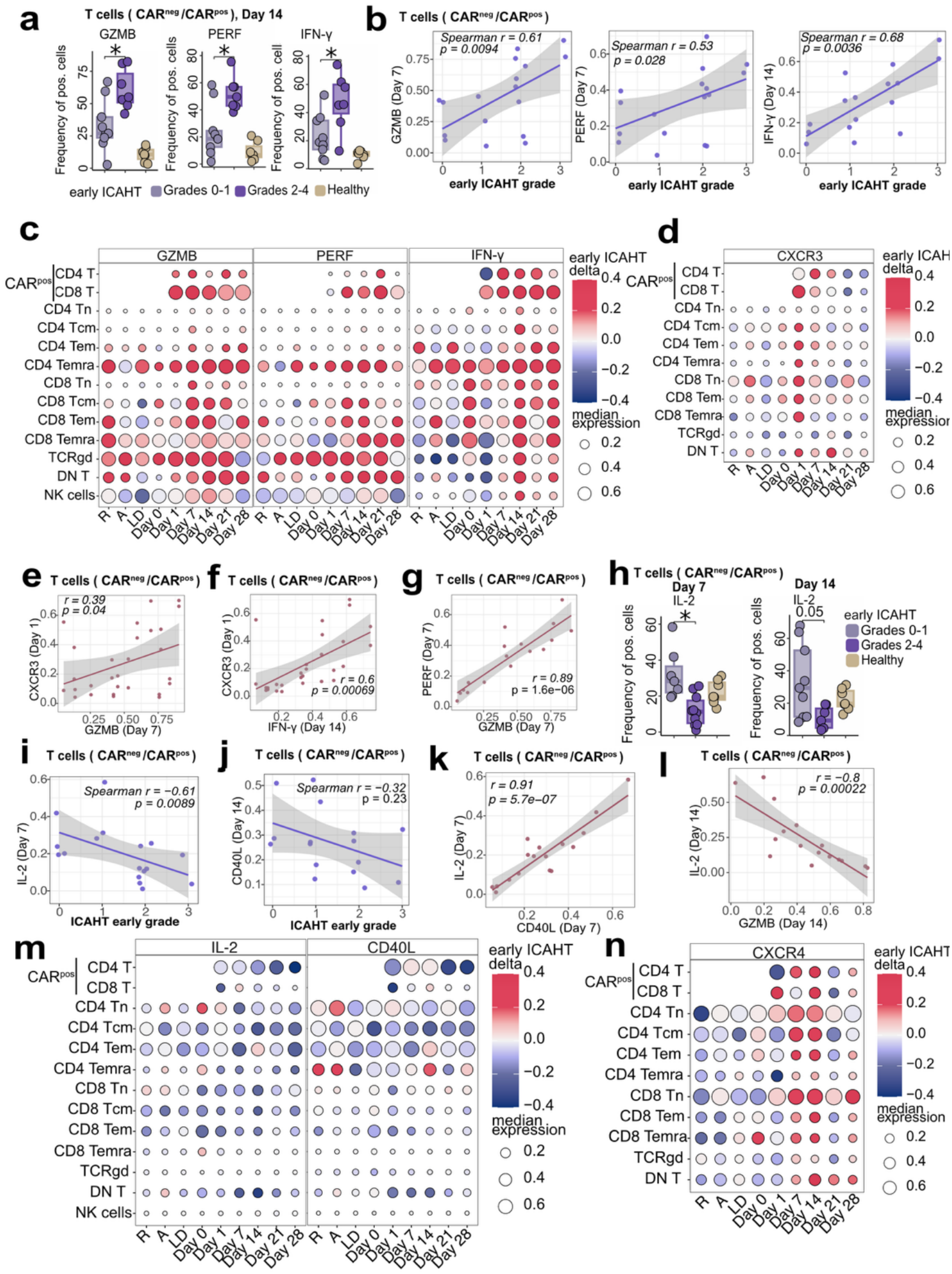
Severe early ICAHT is characterized by T-cell functional reprogramming from helper to cytotoxic phenotypes. (a) Boxplots showing frequency of GZMB, PRF1, IFN-γ positive T (CAR^pos^ / CAR^neg^) cells in patients with mild and severe ICANS and healthy donors. Boxes show the median and interquartile range, whiskers indicate 1.5 times the interquartile range and points represent individual samples. (b) Spearman correlations between ICAHT early grade and frequency of GZMB (day 7), PERF (day 7) and IFN-γ (Day 14) positive T (CAR^pos^ / CAR^neg^) cells. Lines show fitted trends with shaded confidence intervals. Spearman r and P values are shown in each plot. (c) Dot heatmap of GZMB, PERF and IFN-γ expression across CAR^pos^ and CAR^neg^ CD4^+^ and CD8^+^ T cell subsets at indicated time points. Dot size indicates median expression and color indicates the delta of frequency of protein-positive cells between severe and mild early ICAHT groups. (d) Dot heatmap of CXCR3 expression across CAR^pos^ and CAR^neg^ CD4^+^ and CD8^+^ T cell subsets at indicated time points. Dot size indicates median expression and color indicates the delta of frequency of protein-positive cells between severe and mild early ICAHT groups.(e) Spearman correlations between CXCR3 expression in T cells at day 1 and GZMB expression at day 7 in T (CAR^pos^ / CAR^neg^) cells. Lines show fitted trends with shaded confidence intervals. Spearman r and P values are shown in each plot. (f) Spearman correlations between CXCR3 expression in T cells at day 1 and IFN-γ expression at day 14 in T (CAR^pos^ / CAR^neg^) cells. Lines show fitted trends with shaded confidence intervals. Spearman r and P values are shown in each plot. (g) Spearman correlations between PERF expression in T cells at day 7 and GZMB expression at day 14 in T (CAR^pos^ / CAR^neg^) cells. Lines show fitted trends with shaded confidence intervals. Spearman r and P values are shown in each plot (h) Boxplots showing frequency of IL-2 positive T (CAR^pos^ / CAR^neg^) cells in patients with mild and severe ICANS and healthy donors. Boxes show the median and interquartile range, whiskers indicate 1.5 times the interquartile range and points represent individual samples. (i,j) Spearman correlations between ICAHT early grade and day 7 or day 14 T cells expression of IL-2 (i) and CD40L (j). Lines show fitted trends with shaded confidence intervals. Spearman r and P values are shown in each plot. (k) Spearman correlations between IL-2 expression in T cells at day 7 and CD40L expression at day 7 in T cells. Lines show fitted trends with shaded confidence intervals. Spearman r and P values are shown in each plot. (l) Spearman correlations between IL-2 expression in T cells at day 7 and GZMB expression at day 7 in T cells. Lines show fitted trends with shaded confidence intervals. Spearman r and P values are shown in each plot. (m) Dot heatmap of Il-2 and CD40L expression across CAR^pos^ and CAR^neg^ CD4^+^ and CD8^+^ T cell subsets at indicated time points. Dot size indicates median expression, and color indicates the delta of frequency of protein-positive cells between severe and mild early ICAHT groups (n) Dot heatmap of CXCR4 expression across CAR^pos^ and CAR^neg^ CD4^+^ and CD8^+^ T cell subsets at indicated time points. Dot size indicates median expression and color indicates the delta of frequency of protein-positive cells between severe and mild early ICAHT groups. (a-m) Group comparisons, unless otherwise indicated, were performed using limma linear models with empirical Bayes moderated t-tests and Benjamini-Hochberg correction. Asterisks denote adjusted P < 0.05.

**Extended Data Figure 10:**
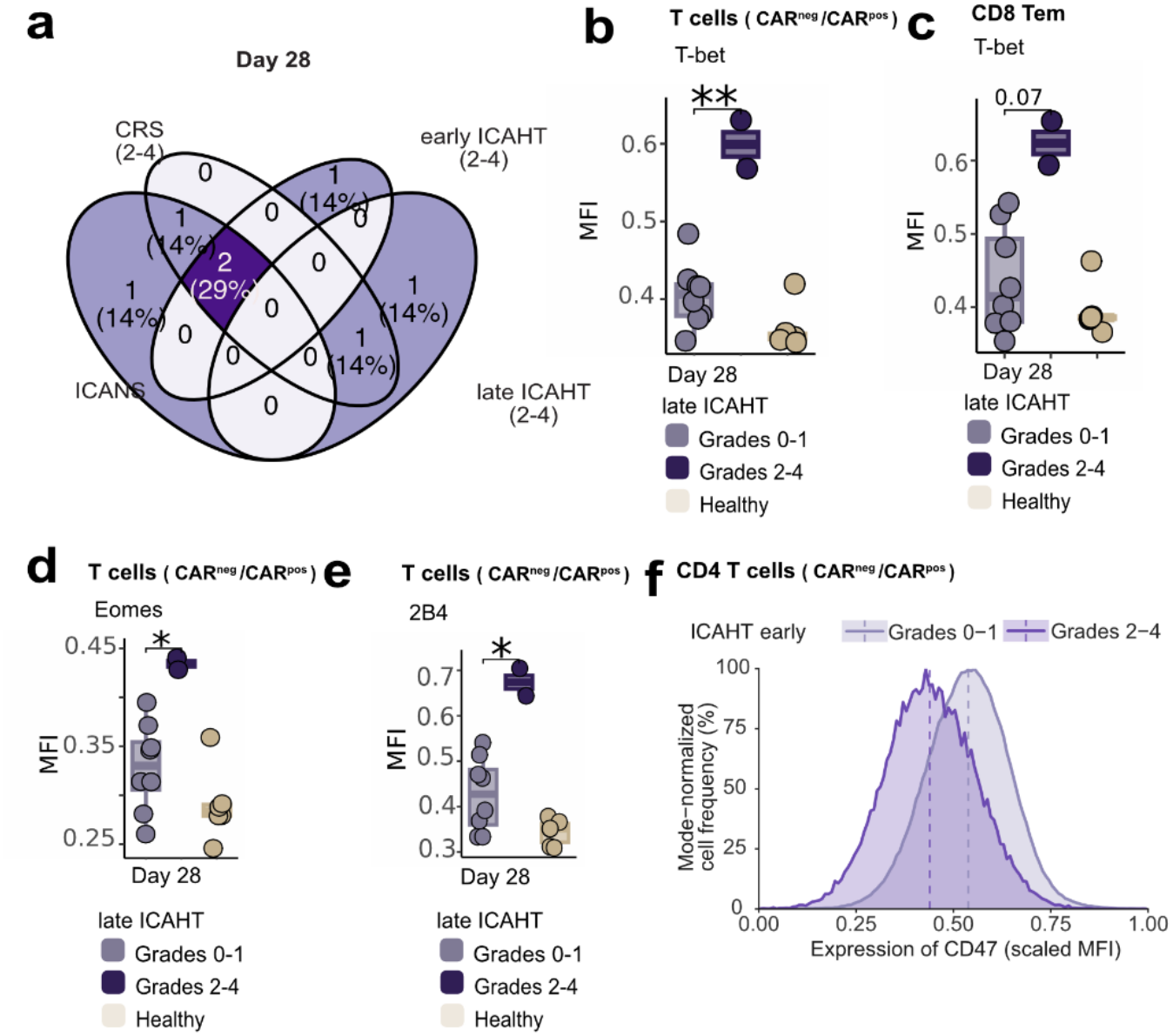
Severe late ICAHT is characterized by increased effector and cytotoxic T cells at day 28. (a) Venn diagrams showing co-occurrence of severe toxicities (grade 2-4) across CRS, ICANS, early ICAHT and late ICAHT at day 28.(b–e) Boxplots showing frequency of T-bet (b), T-bet (c), Eomes (d), 2B4 (e) positive T (CAR^pos^ / CAR^neg^) cells (b, d, e) and CD8^+^ Tem (c) in patients with mild and severe ICANS and healthy donors. Boxes show the median and interquartile range, whiskers indicate 1.5 times the interquartile range and points represent individual samples. (f) Histogram showing mode-normalized CD47 expression in CD4^+^ T cells at day 28, demonstrating reduced CD47 expression in patients with severe early ICAHT (grade 2-4) compared with those with mild early ICAHT (grade 0-1). Boxes show the median and interquartile range, whiskers indicate 1.5 times the interquartile range and points represent individual samples.

