## Supplementary Table 1: Patient cohort and clinical data for "Reprogramming of non-CAR T cells predicts and drives CD19-CAR T cell therapy-associated toxicities in B-cell lymphoma patients"

| patient nr | cohort | gender | age at infusion | diagnosis according to WHO 2022 | CAR T cell product | CRS day start (relative to CAR T infusion) | CRS day resolved (relative to CAR T infusion) |
| --- | --- | --- | --- | --- | --- | --- | --- |
| 1 | cohort 1 | f | 60 | Diffuse large B-cell lymphoma, NOS | axi-cel | 1 | 6 |
| 2 | cohort 1 | m | 63 | Mantle cell lymphoma | brexu-cel | 6 | 26 |
| 3 | cohort 1 | f | 44 | Diffuse large B-cell lymphoma, NOS | axi-cel | 4 | NA |
| 4 | cohort 1 | m | 74 | Diffuse large B-cell lymphoma, NOS | axi-cel | 1 | 22 |
| 5 | cohort 1 | m | 62 | Diffuse large B-cell lymphoma, NOS | axi-cel | 1 | 6 |
| 6 | cohort 1 | f | 67 | Diffuse large B-cell lymphoma, NOS | axi-cel | 1 | 14 |
| 7 | cohort 1 | f | 44 | Diffuse large B-cell lymphoma, NOS | tisa-cel | 1 | 25 |
| 8 | cohort 1 | m | 58 | Primary cutaneous diffuse large B-cell lymphoma, leg [illegible] | axi-cel | 4 | 10 |
| 9 | cohort 1 | f | 59 | Diffuse large B-cell lymphoma, NOS | axi-cel | 2 | 8 |
| 10 | cohort 1 | m | 75 | Primary large B-cell lymphoma of immune-privileged [illegible] | tisa-cel | 2 | 10 |
| 11 | cohort 1 | m | 66 | Diffuse large B-cell lymphoma, NOS | axi-cel | 3 | 7 |
| 12 | cohort 1 | f | 68 | High-grade B-cell lymphoma, NOS | axi-cel | 1 | 5 |
| 13 | cohort 1 | f | 76 | Diffuse large B-cell lymphoma, NOS | tisa-cel | 1 | 5 |
| 14 | cohort 1 | f | 35 | Primary mediastinal large B-cell lymphoma | axi-cel | 3 | 5 |
| 15 | cohort 1 | f | 72 | Mantle cell lymphoma | brexu-cel | 2 | 6 |
| 16 | cohort 1 | m | 44 | High-grade B-cell lymphoma, NOS | axi-cel | 4 | 7 |
| 17 | cohort 1 | f | 71 | Diffuse large B-cell lymphoma/ high grade B-cell lymphoma with MYC and BCL2 rearrangements | tisa-cel | 3 | 5 |
| 18 | cohort 1 | m | 82 | Diffuse large B-cell lymphoma, NOS | tisa-cel | 1 | 7 |
| 19 | cohort 1 | m | 48 | Diffuse large B-cell lymphoma, NOS | axi-cel | 1 | 6 |
| 20 | cohort 1 | m | 76 | Diffuse large B-cell lymphoma, NOS | tisa-cel | 2 | 6 |

| | | | | | | | |
|---|---|---|---|---|---|---|---|
| 21 | cohort 1 | m | 56 | Diffuse large B-cell lymphoma, NOS | axi-cel | 3 | 7 |
| 22 | cohort 1 | m | 61 | Diffuse large B-cell lymphoma/ high grade B-cell lymphoma with MYC and BCL2 rearrangements | tisa-cel | 2 | 11 |
| 23 | cohort 1 | m | 54 | Primary large B-cell lymphoma of immune-privileged [illegible] | tisa-cel | 1 | 8 |
| 24 | cohort 1 | f | 61 | Mantle cell lymphoma | brexu-cel | 3 | 7 |
| 25 | cohort 1 | m | 66 | Diffuse large B-cell lymphoma, NOS | axi-cel | 2 | 6 |
| 26 | cohort 1 | f | 61 | Diffuse large B-cell lymphoma, NOS | tisa-cel | 1 | 5 |
| 27 | cohort 1 | m | 58 | Diffuse large B-cell lymphoma, NOS | axi-cel | NA | NA |
| 28 | cohort 1 | m | 53 | Follicular lymphoma | tisa-cel | NA | NA |
| 29 | cohort 1 | m | 78 | Follicular lymphoma | tisa-cel | NA | NA |
| 30 | cohort 1 | m | 69 | Follicular lymphoma | tisa-cel | NA | NA |
| 31 | cohort 1 | m | 69 | Diffuse large B-cell lymphoma, NOS | tisa-cel | NA | NA |
| 32 | cohort 1 | m | 82 | Diffuse large B-cell lymphoma, NOS | tisa-cel | NA | NA |
| 33 | cohort 1 | m | 85 | Diffuse large B-cell lymphoma, NOS | tisa-cel | NA | NA |
| 34 | cohort 2 | f | 62 | Diffuse large B-cell lymphoma, NOS | tisa-cel | 4 | 15 |
| 35 | cohort 2 | m | 65 | Diffuse large B-cell lymphoma, NOS | tisa-cel | 3 | 5 |
| 36 | cohort 2 | m | 76 | Diffuse large B-cell lymphoma, NOS | axi-cel | 1 | 11 |
| 37 | cohort 2 | m | 54 | High-grade B-cell lymphoma, NOS | tisa-cel | 1 | 7 |
| 38 | cohort 2 | m | 61 | Diffuse large B-cell lymphoma, NOS | tisa-cel | 1 | 7 |
| 39 | cohort 2 | f | 55 | Diffuse large B-cell lymphoma, NOS | axi-cel | 1 | 11 |
| 40 | cohort 2 | m | 67 | Diffuse large B-cell lymphoma/ high grade B-cell lymphoma with MYC and BCL2 rearrangements | tisa-cel | 0 | 6 |
| 41 | cohort 2 | m | 54 | Diffuse large B-cell lymphoma, NOS | tisa-cel | 4 | 6 |
| 42 | cohort 2 | f | 73 | Diffuse large B-cell lymphoma, NOS | tisa-cel | 3 | 5 |
| 43 | cohort 2 | f | 58 | Diffuse large B-cell lymphoma/ high grade B-cell lymphoma with MYC and BCL2 rearrangements | tisa-cel | 2 | 4 |
| 44 | cohort 2 | m | 72 | Diffuse large B-cell lymphoma | tisa-cel | NA | NA |
| 45 | cohort 2 | f | 27 | Diffuse large B-cell lymphoma, NOS | axi-cel | NA | NA |

| | | | | | | | |
|---|---|---|---|---|---|---|---|
| **days to CRS max grade (relative to CAR T infusion)** | **CRS maximum grade according to ASTCT consensus criteria** | **ICANS day start (relative to CAR T infusion)** | **ICANS day resolved (relative to CAR T infusion)** | **days to ICANS max grade (relative to CAR T infusion)** | **ICANS maximum grade according to ASTCT consensus criteria** | **early ICAHT max grade (according to EHA/EBMT)** | **late ICAHT max grade (according to EHA/EBMT)** |
| 4 | 3 | 4 | 139 | 6 | 4 | 1 | 0 |
| 9 | 3 | 7 | 46 | 9 | 4 | 2 | 1 |
| 4 | 2 | 4 | NA | 4 | 4 | 3 | 2 |
| 7 | 2 | 4 | 20 | 6 | 4 | 3 | 3 |
| 1 | 1 | 4 | 30 | 5 | 4 | 1 | 2 |
| 6 | 3 | 6 | 14 | 7 | 4 | 1 | 3 |
| 5 | 4 | 1 | 2 | 1 | 1 | 1 | 2 |
| 4 | 1 | 9 | 11 | 9 | 1 | 1 | 2 |
| 4 | 2 | 7 | 12 | 7 | 1 | 2 | 0 |
| 2 | 1 | 2 | 10 | 2 | 1 | 2 | 1 |
| 5 | 2 | 4 | 12 | 5 | 4 | 2 | 0 |
| 1 | 1 | 3 | 13 | 5 | 4 | 1 | 2 |
| 3 | 2 | 8 | 11 | 8 | 1 | 2 | 0 |
| 3 | 1 | 4 | 11 | 5 | 4 | 2 | 3 |
| 4 | 2 | 8 | 10 | 8 | 2 | 2 | 1 |
| 4 | 1 | 8 | 9 | 8 | 1 | 1 | 0 |
| 4 | 2 | 4 | 9 | 4 | 1 | 0 | 0 |
| 1 | 2 | 6 | 7 | 6 | 2 | 0 | 0 |
| 5 | 2 | 6 | 7 | 6 | 1 | 1 | 0 |
| 4 | 2 | 4 | 7 | 5 | 1 | 0 | 0 |

| | | | | | | | |
|---|---|---|---|---|---|---|---|
| 3 | 1 | 4 | 5 | 4 | 1 | 2 | 1 |
| 3 | 3 | NA | NA | NA | 0 | 2 | NA |
| 1 | 1 | NA | NA | NA | 0 | 1 | 0 |
| 3 | 2 | NA | NA | NA | 0 | 1 | NA |
| 2 | 1 | NA | NA | NA | 0 | 2 | 0 |
| 2 | 2 | NA | NA | NA | 0 | 1 | 0 |
| NA | 0 | NA | NA | NA | 0 | 0 | 0 |
| NA | 0 | NA | NA | NA | 0 | 2 | 0 |
| NA | 0 | NA | NA | NA | 0 | 0 | 0 |
| NA | 0 | NA | NA | NA | 0 | 2 | 2 |
| NA | 0 | NA | NA | NA | 0 | 1 | NA |
| NA | 0 | NA | NA | NA | 0 | 0 | 0 |
| NA | 0 | NA | NA | NA | 0 | 0 | 0 |
| 3 | 3 | 3 | 17 | 4 | 2 | 1 | 0 |
| 3 | 1 | 2 | 21 | 12 | 3 | 1 | NK |
| 1 | 1 | 5 | 12 | 5 | 3 | 0 | 0 |
| 1 | 2 | 4 | 10 | 4 | 1 | 1 | NK |
| 3 | 2 | 3 | 8 | 4 | 2 | 1 | 0 |
| 4 | 2 | NA | NA | NA | 0 | 2 | NK |
| 1 | 1 | NA | NA | NA | 0 | 1 | NA |
| 4 | 1 | NA | NA | NA | 0 | 0 | 0 |
| 3 | 1 | NA | NA | 0 | 0 | 0 | 0 |
| 3 | 2 | NA | NA | 0 | 0 | 0 | 0 |
| NA | 0 | NA | NA | NA | 0 | 1 | 3 |
| NA | 0 | NA | NA | NA | 0 | 0 | NK |

| | | | | | | | |
|---|---|---|---|---|---|---|---|
| **steroids (within 1st month post CAR T infusion)** | **steroids total days of application (within 1st month post CAR T infusion)** | **tocilizumab (within 1st month post CAR T infusion)** | **tocilizumab total days of application (within 1st month post CAR T infusion)** | **prophylactic tocilizumab** | **transfer to ICU** | **day of discharge (relative to CAR T infusion)** | **new treatment since previous staging (month 3)** |
| Yes | 14 | Yes | 3 | No | Yes | 139 | No |
| Yes | 21 | Yes | 2 | No | Yes | NA | NA |
| Yes | 24 | Yes | 2 | Yes | Yes | NA | NA |
| Yes | 24 | Yes | 3 | No | Yes | 35 | No |
| Yes | 23 | Yes | 2 | No | No | 36 | No |
| Yes | 23 | Yes | 4 | No | Yes | 22 | Yes |
| Yes | 24 | Yes | 2 | No | Yes | 57 | Yes |
| No | 0 | No | 0 | No | No | 13 | No |
| Yes | 1 | Yes | 1 | No | No | 15 | No |
| No | 0 | No | 0 | Yes | No | 12 | No |
| Yes | 8 | No | 0 | No | No | 13 | Yes |
| Yes | 12 | No | 0 | No | Yes | 26 | No |
| No | 0 | No | 0 | No | No | 14 | No |
| Yes | 23 | Yes | 1 | No | Yes | 20 | No |
| Yes | 4 | Yes | 1 | No | No | 15 | No |
| No | 0 | No | 0 | No | No | 11 | Yes |
| No | 0 | No | 0 | No | No | 14 | No |
| Yes | 3 | Yes | 2 | Yes | No | 11 | NA |
| No | 0 | Yes | 1 | No | No | 16 | No |
| Yes | 2 | Yes | 1 | No | No | 13 | No |

| | | | | | | | |
|---|---|---|---|---|---|---|---|
| No | 0 | Yes | 2 | No | No | 10 | No |
| Yes | 7 | Yes | 2 | No | Yes | NA | NA |
| No | 0 | No | 0 | No | No | 11 | Yes |
| No | 0 | Yes | 2 | No | No | 10 | NA |
| No | 0 | Yes | 1 | No | No | 11 | No |
| No | 0 | Yes | 1 | No | No | 10 | Yes |
| No | 0 | No | 0 | No | No | 11 | No |
| No | 0 | No | 0 | No | No | 10 | No |
| No | 0 | No | 0 | No | No | 10 | No |
| No | 0 | No | 0 | No | No | 10 | No |
| No | 0 | No | 0 | No | No | 11 | Yes |
| No | 0 | No | 0 | Yes | No | 10 | Yes |
| No | 0 | No | 0 | Yes | No | 10 | No |
| Yes | 9 | Yes | 2 | No | No | 17 | No |
| Yes | 12 | No | 0 | No | No | 22 | No |
| Yes | 12 | No | 0 | No | Yes | 17 | No |
| No | 0 | Yes | 3 | No | No | 15 | No |
| No | 0 | Yes | 1 | No | No | 13 | No |
| No | 0 | No | 0 | No | No | 11 | Yes |
| No | 0 | No | 0 | No | No | 9 | NA |
| No | 0 | No | 0 | No | No | 10 | Yes |
| No | 0 | No | 0 | No | No | 11 | No |
| No | 0 | No | 0 | No | No | 11 | No |
| No | 0 | No | 0 | No | No | 13 | No |
| No | 0 | No | 0 | No | No | 10 | No |

| | | | |
|---|---|---|---|
| **remission status month 3 post CAR T infusion** | **day of disease progression post CAR T infusion** | **day of death post CAR T infusion** | **reason of death** |
| CR | NA | 158 | infection |
| NA | NA | 46 | other |
| NA | NA | 26 | infection |
| CR | 231 | 276 | cancer-related |
| CR | NA | NA | NA |
| NA | NA | NA | NA |
| No_CR | 35 | 130 | cancer-related |
| CR | 135 | NA | NA |
| CR | NA | NA | NA |
| No_CR | 132 | 1338 | cancer-related |
| No_CR | 66 | NA | NA |
| No_CR | 50 | 103 | cancer-related |
| CR | NA | NA | NA |
| CR | NA | NA | NA |
| CR | NA | NA | NA |
| No_CR | 77 | 172 | cancer-related |
| No_CR | 127 | 556 | cancer-related |
| No_CR | 22 | 36 | cancer-related |
| No_CR | NA | NA | NA |
| CR | NA | NA | NA |

| | | | |
|---|---|---|---|
| CR | 108 | 298 | cancer-related |
| NA | NA | 11 | other |
| NA | 115 | 289 | cancer-related |
| No_CR | 35 | 35 | cancer-related |
| No_CR | 125 | NA | NA |
| No_CR | 37 | NA | NA |
| No_CR | NA | 1520 | other |
| CR | NA | NA | NA |
| CR | NA | 1351 | infection |
| No_CR | 93 | 803 | cancer-related |
| NA | NA | NA | NA |
| No_CR | 36 | 263 | cancer-related |
| CR | NA | NA | NA |
| CR | NA | 929 | infection |
| CR | NA | 1188 | NK |
| CR | NA | 1008 | other |
| No_CR | 90 | 178 | cancer-related |
| CR | NA | NA | NA |
| No_CR | 105 | 282 | cancer-related |
| No_CR | 7 | 9 | cancer-related |
| No_CR | 63 | 629 | cancer-related |
| CR | 136 | 174 | cancer-related |
| No_CR | 85 | 255 | cancer-related |
| CR | NA | 1037 | other |
| CR | 357 | NA | NA |
