## Supplementary Table S2: Antibody panels for "Reprogramming of non-CAR T cells predicts and drives CD19-CAR T cell therapy-associated toxicities in B-cell lymphoma patients"

### Supplementary Table S2: Antibodies used in the TNK panel

| Fluorochrome | Specificity | Clone | Manufacturer | Staining step |
| --- | --- | --- | --- | --- |
| BUV395 | TIGIT | 741182 | BD Biosciences | Surface |
| BUV496 | CD16 | 3G8 | BD Biosciences | Surface |
| BUV563 | CD69 | FN50 | BD Biosciences | Surface |
| BUV615 | PD-1 | EH12.1 | BD Biosciences | Surface |
| BUV661 | CX3CR1 | 2A9-1 | BD Biosciences | Surface |
| BUV737 | CD39 | TU66 | BD Biosciences | Surface |
| BUV805 | CD45RA | HI100 | BD Biosciences | Surface |
| LIVE/DEAD Fixable Blue | Viability (dead cells) | n/a (amine-reactiv[illegible] | Thermo Fisher / Invitrogen | Viability |
| Super Bright 436 | CD19 | SJ25C1 | Thermo Fisher / eBioscience | Surface |
| BV421 | CD56 | 5.1H11 | BioLegend | Surface |
| Pacific Blue | CD3 | UCHT1 | BioLegend | Surface |
| BV480 | Ki-67 | B56 | BD Biosciences | Intracellular |
| BV510 | CD127 | A019D5 | BioLegend | Surface |
| BV570 | CD27 | O323 | BioLegend | Surface |
| BV605 | CD226 | 11A8 | BioLegend | Surface |
| BV650 | ICOS | C398.4A | BioLegend | Surface |
| BV711 | T-bet | 4B10 | BioLegend | Intracellular |
| BV750 | NKG2D | 1D11 | BD Biosciences | Surface |
| BV785 | CCR7 | G043H7 | BioLegend | Surface |
| Alexa Fluor 488 | TCF1 | C63D9 | Cell Signaling Technology | Intracellular |
| Spark Blue 550 | CD8 | SK1 | BioLegend | Surface |
| Spark Blue 574 | CD4 | SK3 | BioLegend | Surface |
| Biotin | CAR T detection reagent | n/a (recombinant [illegible] | Miltenyi Biotec | Surface, step 1 (biotinylated) |
| BB630 | Streptavidin | n/a | BD Biosciences (custom conjuga[illegible] | Surface, step 2 |
| BB660 | CD161 | DX12 | BD Biosciences (custom conjuga[illegible] | Surface |
| PerCP | CD45 | HI30 | BioLegend | Surface |
| BB700 | TIM-3 | 7D3 | BD Biosciences | Surface |

| | | | | |
|---|---|---|---|---|
| PerCP-eFluor 710 | LAG-3 | 3DS223H | Thermo Fisher / eBioscience | Surface |
| RB780 | CTLA-4 | BNI3 | BD Biosciences | Intracellular |
| PE | TOX | REA473 | Miltenyi Biotec | Intracellular |
| PE/Dazzle 594 | CD95 | DX2 | BioLegend | Surface |
| PE/Cy5 | TCR γ/δ | IMMU510 | Beckman Coulter | Surface |
| PE/Cy5.5 | FoxP3 | PCH101 | Thermo Fisher / eBioscience | Intracellular |
| PE/Cy7 | Granzyme K | GM26E7 | BioLegend | Intracellular |
| PE/Fire 810 | KLRG1 | SA231A2 | BioLegend | Surface |
| APC | 2B4 | C1.7 | BioLegend | Surface |
| Spark NIR 685 | CD25 | BC96 | BioLegend | Surface |
| Alexa Fluor 700 | Granzyme B | GB11 | BD Biosciences | Intracellular |
| APC-eFluor 780 | Eomes | WD1928 | Thermo Fisher / eBioscience | Intracellular |
| APC/Fire 810 | CD38 | HIT2 | BioLegend | Surface |

### Supplementary Table S2: Antibodies used in the SURFACE panel

| Fluorochrome | Specificity | Clone | Manufacturer |
| --- | --- | --- | --- |
| BUV395 | HLA-DR | G46-6 | BD Biosciences |
| BUV496 | CD49a | SR84 | BD Biosciences |
| BUV563 | CD27 | M-T271 | BD Biosciences |
| BUV615 | CCR4 | 1G1 | BD Biosciences |
| BUV737 | CD16 | 3G8 | BD Biosciences |
| BUV805 | CD45RA | HI100 | BD Biosciences |
| LIVE/DEAD Fixable Blue | Viability (de[illegible] | n/a (amine-reactiv[illegible] | Thermo Fisher / Invitrogen |
| BV421 | CD56 | 5.1H11 | BioLegend |
| Pacific Blue | CD3 | UCHT1 | BioLegend |
| BV480 | Ki-67 | B56 | BD Biosciences |
| BV510 | CD127 | A019D5 | BioLegend |
| BV570 | CD20 | 2H7 | BioLegend |
| BV605 | CD47 | CC2C6 | BioLegend |
| BV650 | CXCR3 | G025H7 | BioLegend |
| BV711 | CCR6 | G034E3 | BioLegend |
| BV750 | CXCR5 | J252D4 | BioLegend |
| BV785 | CD62L | DREG-56 | BioLegend |
| FITC | CD57 | HCD57 | BioLegend |
| Spark Blue 550 | CD8 | SK1 | BioLegend |
| Spark Blue 574 | CD4 | SK3 | BioLegend |
| Biotin | CAR T dete[illegible] | n/a (recombinant [illegible] | Miltenyi Biotec |
| BB630 | Streptavidi[illegible] | n/a | BD Biosciences (custom conjuga[illegible] |
| BB660 | CD1c | F10/21A3 | BD Biosciences (custom conjuga[illegible] |
| PerCP | CD45 | HI30 | BioLegend |
| BB700 | CXCR4 | 12G5 | BD Biosciences |
| RB780 | CD25 | 2A3 | BD Biosciences |
| PE | iNKT TCR | 6B11 | BioLegend |
| RY586 | CD19 | SJ25C1 | BD Biosciences |
| PE/Dazzle 594 | CCR2 | K036C2 | BioLegend |
| PE/Cy5 | TCR γ/δ | IMMU510 | Beckman Coulter |
| PE/Cy5.5 | CD11c | 3.9 | BioLegend |
| PE/Cy7 | Helios | 22F6 | BioLegend |
| PE/Fire 810 | CD86 | IT2.2 | BioLegend |
| APC | CD172a | 15-414 | BioLegend |
| Spark NIR 685 | FOXP3 | 206D | BioLegend |
| R718 | CCR7 | 3D12 | BD Biosciences |
| APC/Fire 750 | CD123 | 6H6 | BioLegend |
| APC/Fire 810 | CD14 | 63D3 | BioLegend |

| Staining step |
| --- |
| Surface |
| Surface |
| Surface |
| Surface (37 °C step) |
| Surface |
| Surface |
| Viability |
| Surface |
| Surface |
| Intracellular |
| Surface |
| Surface |
| Surface |
| Surface (37 °C step) |
| Surface (37 °C step) |
| Surface (37 °C step) |
| Surface |
| Surface |
| Surface |
| Surface |
| Surface, step 1 (biotinylated) |
| Surface, step 2 |
| Surface |
| Surface |
| Surface (37 °C step) |
| Surface |
| Surface |
| Surface |
| Surface (37 °C step) |
| Surface |
| Surface |
| Intracellular |
| Surface |
| Surface |
| Intracellular |
| Surface (37 °C step) |
| Surface |
| Surface |

### Supplementary Table S2: Antibodies used in the CYTOKINE panel

| Fluorochrome | Specificity | Clone | Manufacturer |
| --- | --- | --- | --- |
| BUV395 | CD33 | WM53 | BD Biosciences |
| BUV661 | CD154 (CD40L) | TRAP1 | BD Biosciences |
| BUV737 | CD56 | NCAM16.2 | BD Biosciences |
| BUV805 | CD45RA | HI100 | BD Biosciences |
| LIVE/DEAD Fixable Blue | Viability (dead cells [illegible] | n/a (amine-reactiv[illegible] | Thermo Fisher / Invitrogen |
| BV421 | IL-5 | JES1-39D10 | BioLegend |
| V450 | IFN-γ | B27 | BD Biosciences |
| Super Bright 436 | CD20 | 2H7 | Thermo Fisher / eBioscience |
| BV570 | CD3 | UCHT1 | BioLegend |
| BV605 | CD27 | O323 | BioLegend |
| BV650 | CCR7 | G043H7 | BioLegend |
| BV711 | IL-2 | MQ1-17H12 | BioLegend |
| BV750 | TNF | MAb11 | BD Biosciences |
| BV786 | IL-10 | JES3-9D7 | BD Biosciences |
| Alexa Fluor 488 | TCF1 | C63D9 | Cell Signaling Technology |
| Biotin | CAR T detection re[illegible] | n/a (recombinant [illegible] | Miltenyi Biotec |
| BB630-P2 | Streptavidin | n/a | BD Biosciences (custom conjuga[illegible] |
| Spark Blue 550 | CD4 | SK3 | BioLegend |
| PerCP | CD45 | HI30 | BioLegend |
| PerCP/Cy5.5 | Perforin | dG9 | BioLegend |
| PE | GM-CSF | BVD2-21C11 | BD Biosciences |
| PE/Dazzle 594 | IL-6 | MQ2-13A5 | BioLegend |
| PE/Cy5 | TCR γ/δ | IMMU510 | Beckman Coulter |
| PE/Cy5.5 | FoxP3 | PCH101 | Thermo Fisher / eBioscience |
| RB780 | CD25 | 2A3 | BD Biosciences |
| PE/Fire 810 | KLRG1 | SA231A2 | BioLegend |
| APC | IL-4 | MP4-25D2 | BD Biosciences |
| Spark NIR 685 | CD127 | A019D5 | BioLegend |
| Alexa Fluor 700 | Granzyme B | GB11 | BD Biosciences |
| APC/Cy7 | IL-17A | BL168 | BioLegend |
| APC/Fire 810 | CD8 | SK1 | BioLegend |

| Staining step |
| --- |
| Surface |
| Surface |
| Surface |
| Surface |
| Viability |
| Intracellular |
| Intracellular |
| Surface |
| Surface |
| Surface |
| Surface (37 °C step) |
| Intracellular |
| Intracellular |
| Intracellular |
| Intracellular |
| Surface, step 1 (biotinylated) |
| Surface, step 2 |
| Surface |
| Surface |
| Intracellular |
| Intracellular |
| Intracellular |
| Surface |
| Intracellular |
| Surface |
| Surface |
| Intracellular |
| Surface |
| Intracellular |
| Intracellular |
| Surface |
